# Rhomboid-like Derlins are membrane-embedded holdases that protect the cellular free ubiquitin pool

**DOI:** 10.64898/2026.12.09.772729

**Authors:** Devanshi Agarwal, Aranyani Carter-Perkins, Naoya Murao, Jasmine J. Jung, Hisae Kadowaki, Hideki Nishitoh, Sonya Neal

## Abstract

The cellular pool of free ubiquitin is finite, yet must be replenished as demand for protein quality control rises. Here, we identify rhomboid pseudoprotease Derlins as safeguards of ubiquitin homeostasis, revealing a function beyond their established role in ER-associated degradation (ERAD). Loss of yeast Derlin function drives misfolded membrane proteins into ubiquitinated aggregates, depleting free ubiquitin and impairing growth. Restoring ubiquitin availability rescues growth without dissolving the aggregates, demonstrating that ubiquitin depletion, rather than aggregation itself, underlies the growth defect. Notably, we utilized an in vitro platform where purified yeast Derlin Dfm1 prevents aggregation of an ERAD membrane substrate in an ATP-independent manner, revealing an intrinsic holdase activity. This role is conserved across species: Derlin loss in human cells lowers free ubiquitin, slows proliferation, and heightens sensitivity to inhibition of ubiquitin-recycling deubiquitinases, while central nervous system-specific Derlin knockout mice exhibit reduced free ubiquitin in the frontal cortex. Together, these findings establish Derlins as key regulators of ubiquitin availability at the ER membrane, directly linking membrane protein quality control to systemic ubiquitin supply. This mechanism carries broad implications for proteostasis, PROTAC optimization, and diseases driven by ubiquitin imbalance.

## Introduction

Ubiquitination governs an extraordinary breadth of cellular processes. Beyond marking proteins for proteasomal destruction, it directs DNA damage repair, endocytosis, cell-cycle progression, autophagy, and programmed cell death (Komander & Rape, 2012). Ubiquitin (Ub) itself is a small, 76-amino-acid protein, which covalently attaches to substrates through an enzymatic cascade in which an E1 activates Ub, an E2 carries it, and an E3 ligase directs its transfer to selected targets (Hershko & Ciechanover, 1998; Pickart, 2001). Substrates can be mono-ubiquitinated or polyubiquitinated, and the lysine residue through which a polyubiquitin chain is assembled determines the fate of the modified protein: K63 linkages are associated with DNA damage while K48 linkages signal proteasomal degradation (Y. Chen et al., 2022; Damgaard, 2021)). Because each conjugation event temporarily draws from a finite pool of free Ub, the capacity of the ubiquitin system depends on a balance between Ub synthesis, conjugation, and recovery by deubiquitinating enzymes (DUBs) (Harrigan et al., 2017; Park & Ryu, 2014a; Snyder & Silva, 2021). Disrupting this balance has profound consequences. Deletion of the stress-inducible polyubiquitin gene *Ubc* in mice reduces cellular Ub availability, impairs cell-cycle progression and stress tolerance, and causes embryonic lethality (Ryu et al., 2007). Similarly, loss of the proteasome-associated DUB USP14 depletes free Ub in *ataxia* mice and produces severe synaptic and neuromuscular defects (P. C. Chen et al., 2009; Wilson et al., 2002). Synaptic Ub pools are particularly vulnerable because distal neuronal compartments lie far from sites of Ub synthesis and therefore depend heavily on local Ub recycling (P. C. Chen et al., 2009a). Together, these findings establish that maintaining free Ub is not simply a consequence of ubiquitin signaling but a fundamental requirement for cellular and organismal homeostasis, one whose disruption can lead to stress and disease (Park & Ryu, 2014b).

At the endoplasmic reticulum (ER), ubiquitin is central to ER-associated degradation (ERAD), a quality-control pathway that recognizes and eliminates misfolded or damaged ER proteins (Agarwal et al., 2026; Bhaduri et al., 2022; Krshnan et al., 2022). During ERAD, ER-resident E3 ligases polyubiquitinate defective substrates, marking them for removal from the ER (a process known as retrotranslocation), and degradation by the cytosolic proteasome (Hampton & Sommer, 2012; Vembar & Brodsky, 2008). For aberrant integral membrane substrates, they must first be extracted from the lipid bilayer before being degraded by the proteasome (Neal et al., 2017, 2018). ERAD substrates are classified as ERAD-L, ERAD-M, or ERAD-C according to the location of the misfolded “lesion.” ERAD-L substrates show misfolded regions in the ER lumen, ERAD-M substrates show a misfolded lesion in their membrane-spanning domains, and ERAD-C substrates show a misfolded lesion in their cytosolic domains (Carvalho et al., 2006; Vashist & Ng, 2004). In *S. cerevisiae*, distinct E3 ligases act on each substrate class: Hrd1 ubiquitinates ERAD-L and ERAD-M substrates, and Doa10 ubiquitinates ERAD-C substrates (Bays et al., 2001; Hampton et al., 1996; Ravid et al., 2006; Swanson et al., 2001). We previously identified the rhomboid pseudoprotease yeast Derlin Dfm1 as a central mediator for retrotranslocating misfolded multi-spanning membrane proteins, specifically ERAD-M and ERAD-C substrates (Neal et al., 2018). Yeast Derlin Dfm1 directly recruits the AAA-ATPase Cdc48, the yeast homolog of mammalian p97/VCP, which supplies the energy required to drive substrate retrotranslocation from the ER membrane, and works with both the Hrd1 and Doa10 E3 ligases (Neal et al., 2017, 2018). This function is conserved in the mammalian Derlin homologs, Derlin-1, Derlin-2, and Derlin-3, establishing Derlins as evolutionarily conserved factors of ERAD (Greenblatt et al., 2011; Hoelen et al., 2015; Nejatfard et al., 2021a; Oda et al., 2006).

Notably, our previous studies suggested that yeast Dfm1 performs a second function that is mechanistically separable from its ATP-driven ERAD retrotranslocation function. A Dfm1 mutant unable to recruit Cdc48 still prevents misfolded membrane proteins from accumulating in detergent-insoluble aggregates, suggesting a “chaperone-like” function (Kandel et al., 2023). Although misfolded membrane proteins aggregate in cells lacking Dfm1, they cause a growth defect only when they can be ubiquitinated: a lysine-free substrate, unable to be ubiquitinated, still aggregates but does not produce comparable toxicity (Kandel et al., 2023). Aggregation alone is therefore insufficient to explain the loss of cellular fitness. We hypothesized instead that aggregated, ubiquitinated membrane substrates act as a Ub sink: by retaining Ub conjugates that are not efficiently processed and recycled, these substrates reduce the free Ub pool available for other essential cellular processes. Thus, a local defect in ER membrane protein quality control may compromise Ub homeostasis throughout the cell.

Here, we tested whether Dfm1 protects the free Ub pool by limiting the accumulation of ubiquitinated membrane proteins. We find that loss of Dfm1 causes K48-linked Ub conjugates to accumulate and deplete free Ub. Increasing Ub availability, either through Ub overexpression or by elevating the proteasome-associated DUB Ubp6, rescues cellular growth without reversing substrate aggregation, demonstrating that Ub depletion, rather than aggregation itself, is a principal driver of toxicity. Furthermore, reconstituting purified yeast Dfm1 together with its misfolded client into POPC liposomes, we show that Dfm1 prevents client aggregation within the lipid bilayer in the absence of ATP and of Cdc48 recruitment, identifying an intrinsic holdase activity directed at a membrane-embedded substrate. Finally, we show that loss of mammalian Derlins reduces free Ub in human cells and mouse brain, indicating that this function is conserved across species and physiologically relevant. Together, our findings reveal an unexpected holdase function for Derlins that safeguards Ub availability during membrane protein quality control and establishes the ER membrane as an important site of Ub homeostasis.

## Results

### Integral misfolded membrane proteins aggregate and impair growth in the absence of Dfm1

By utilizing a substrate-toxicity assay, we previously demonstrated that the accumulation of misfolded membrane proteins in the absence of Dfm1 in *S. cerevisiae* causes severe growth defects. Specifically, expression of ERAD-M and ERAD-C substrates impairs growth in *dfm1Δ* cells, whereas expression of the misfolded luminal ERAD-L substrate CPY* does not (Kandel et al., 2023; Neal et al., 2018). We therefore asked whether the misfolded state of a membrane protein is sufficient to trigger growth stress, using a normally folded ER import translocon Sec61-GFP and its conditionally misfolded mutant, Sec61-2-GFP (Deshaies & Schekman, 1987). Yeast strains expressing each substrate from a galactose-inducible promoter were serially diluted and spotted onto selection plates containing dextrose or galactose to repress or induce substrate expression, respectively. After seven days, normally folded Sec61-GFP did not impair growth, whereas misfolded Sec61-2-GFP caused a growth defect in the absence of Dfm1 (**Fig. 1A**). The growth defect caused by misfolded Sec61-2-GFP prompted us to examine whether this substrate also aggregates in the absence of Dfm1. We previously reported that Dfm1 has a chaperone-like function that prevents membrane protein aggregation. The retrotranslocation-deficient Dfm1-*5Ashp* mutant, which cannot recruit the ATPase Cdc48 (**Fig. 1B**), prevents aggregation of ERAD membrane substrates Hmg2, Pdr5*, and Ste6*, as well as the disease-associated substrate CFTR and its F508Δ mutant (Kandel et al., 2023). Because Dfm1-*5Ashp* retains this anti-aggregation activity despite its retrotranslocation defect, it allows us to distinguish Dfm1’s chaperone-like function from its role in retrotranslocation. We wanted to examine whether Dfm1 also prevents aggregation of normally folded Sec61 by utilizing the detergent solubilization assay (**Fig. 1C**). In this assay, microsomes are isolated from lysed cells, treated with a mild detergent, and centrifuged to separate aggregated (P) from nonaggregated fractions (S). Normally folded Sec61-GFP remained nonaggregated (S) in *dfm1Δ* cells (**Fig. 1E**), whereas misfolded Sec61-2-GFP was detected in the aggregated fraction (P) (**Fig. 1D**). Consistent with our previous findings, addback of Dfm1-*5Ashp* rescued the aggregation phenotype in *dfm1Δ* cells expressing Sec61-2-GFP whereas normally folded Sec61 remained in the nonaggregated fraction, supporting a role for Dfm1’s chaperone-like activity towards misfolded membrane substrates and not normally folded membrane substrates.

**Figure 1.**
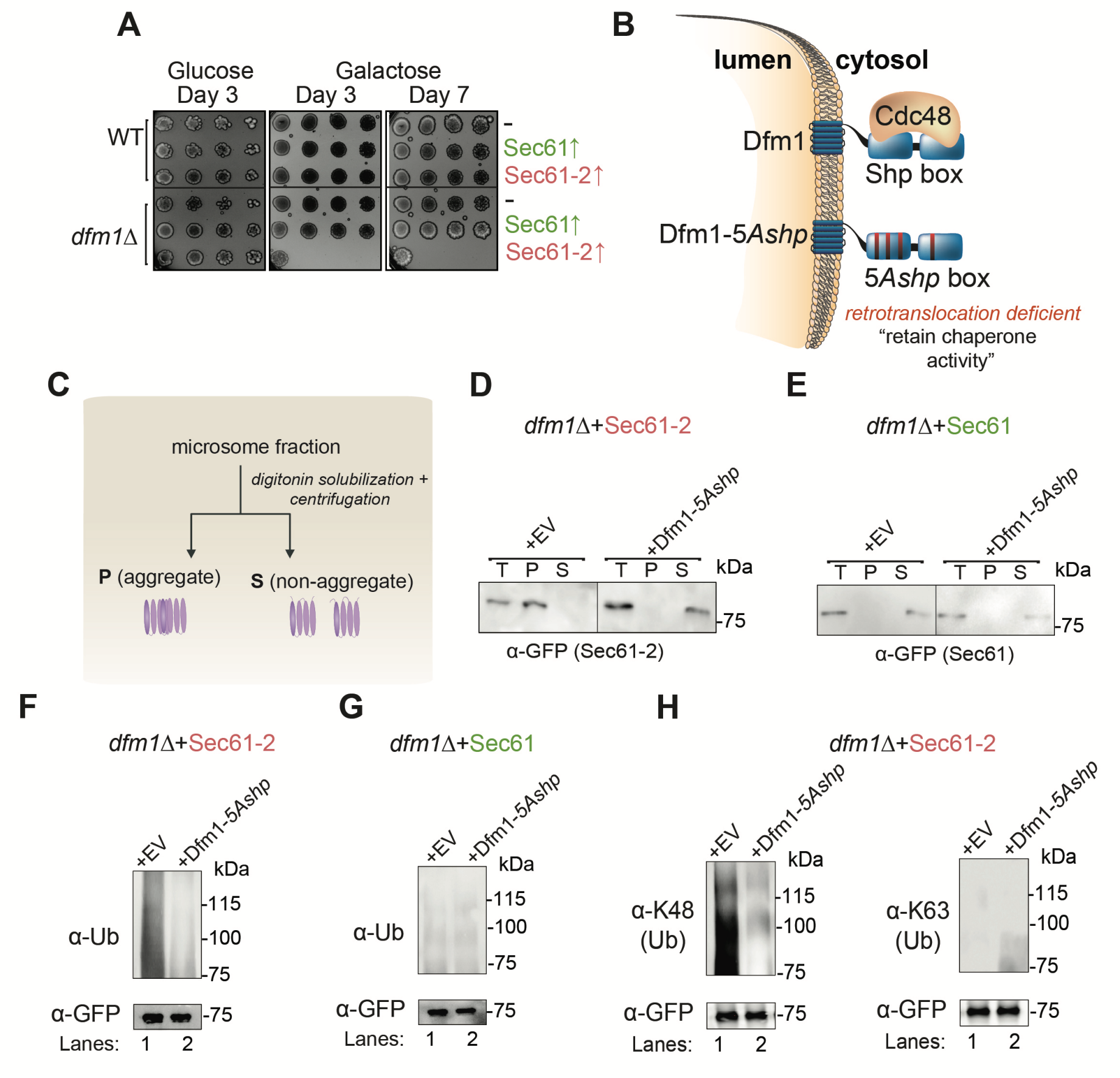
Dfm1’s chaperone-like function limits growth stress, aggregation and polyubiquitination of the ERAD-M substrate Sec61-2. **A**.Growth of WT and *dfm1*Δ cells carrying empty vector, *GAL*pr-*SEC61-GFP* or *GAL*pr-*SEC61-2-GFP*, assessed by substrate toxicity assay. Five-fold serial dilutions were spotted onto glucose or galactose-containing plates, the latter to drive substrate overexpression, and imaged after 3 days (glucose and galactose) and 7 days (galactose). Performed in three biological replicates, each with two technical replicates (N = 3). **B**.Schematic of Dfm1 and Dfm1-5Ashp at the ER membrane. The cytosolic tail of Dfm1 contains an SHP box that recruits Cdc48. In Dfm1-5Ashp this motif is substituted with alanine, abolishing Cdc48 recruitment and rendering the protein retrotranslocation-deficient while leaving the membrane domain intact. **C**.Schematic of the detergent-solubilization assay. Isolated microsomes are treated with 1% digitonin and centrifuged to separate an aggregated fraction (P, pellet) from a non-aggregated fraction (S, supernatant); fractions are resolved by SDS-PAGE and immunoblotted for the substrate. **D**.Detergent solubility of misfolded Sec61-2 in *dfm1*Δ cells carrying empty vector or DFM1*-5Ashp*. T, total; P, pellet; S, supernatant. Blotted with anti-GFP. Performed in three biological replicates (N = 3). **E**.As in (D), for normally folded Sec61 in *dfm1*Δ cells. Sec61 remains in the soluble fraction irrespective of DFM1*-5Ashp*, establishing that the redistribution in (D) is specific to the misfolded substrate. **F**.Ubiquitination of Sec61-2. Sec61-2-GFP was immunoprecipitated from microsomes of *dfm1*Δ cells carrying empty vector (lane 1) or DFM1*-5Ashp* (lane 2) and immunoblotted with anti-ubiquitin and anti-GFP. Performed in three biological replicates (N = 3). **G**.As in (F), for folded Sec61 in *dfm1*Δ cells. **H**.Immunoprecipitated Sec61-2-GFP from *dfm1*Δ cells carrying empty vector (lane 1) or DFM1*-5Ashp* (lane 2) was probed with linkage-specific antibodies against K48- (left) and K63-linked (right) polyubiquitin and anti-GFP for the substrate. Performed in three biological replicates (N = 3).

### Sec61-2 aggregate interactome is largely unchanged by loss of Dfm1

We tested whether the growth defect in *dfm1Δ* cells expressing misfolded Sec61-2 is a result from aggregates trapping proteins needed for cell growth. To address this, we immunoprecipitated Sec61-2-GFP from WT and *dfm1Δ* cells and utilized mass spectrometry to identify the proteins associated with it. The Sec61-2 interactomes were very similar between the two strains. Of the 728 proteins detected in both, 98% changed by less than two-fold, and the overall profiles were highly correlated (r = 0.992; **Fig. S1A**). We also recovered similar amounts of Sec61-2, Cdc48, and the chaperones Ssa1, Hsp104, and Hsp82 from WT and *dfm1Δ* cells. Only 13 of the 777 proteins tested showed a significant change of more than two-fold. However, the two largest changes, Mcm5 and the uncharacterized ORF Ylr179c, were detected in only one genotype (**Fig. S1B)**. In particular, the ERAD/ubiquitin–proteasome, chaperone/heat-shock, and prion/aggregation-prone groups, those most likely to be depleted if aggregates sequestered quality-control machinery (Olzscha et al., 2011), showed no significant changes (**Fig. S1C**). Together, these results provide no evidence that Sec61-2 aggregates trap protein factors and thereby cause the growth defect in *dfm1Δ* cells. We therefore investigated other potential sources of growth stress.

**Supplementary Figure S1.**
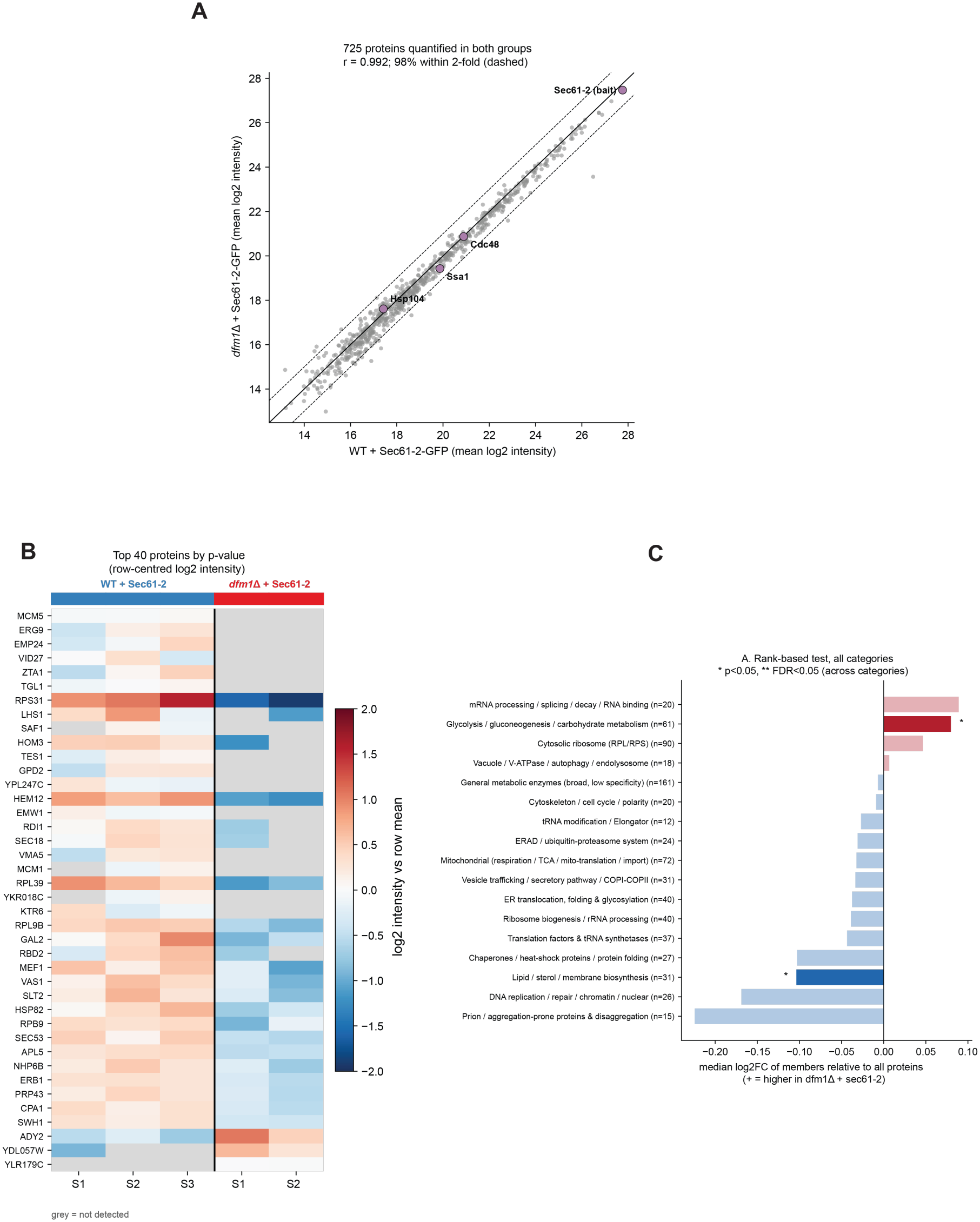
The Sec61-2 interactome is essentially unchanged by loss of Dfm1. **A**.Correlation of protein intensities from Sec61-2-GFP immunoprecipitations in WT and *dfm1*Δ cells. Each point is one protein (mean log2 intensity, 725 proteins quantified in both groups); the solid line is the diagonal and dashed lines mark two-fold boundaries. Pearson r = 0.992, with 98% of proteins within two-fold. The bait Sec61-2 and the interactors Cdc48, Ssa1 and Hsp104 are highlighted. **B**. Heat map of the 40 proteins with the lowest p-values, shown as row-centred log_2_ intensity for each replicate (WT + Sec61-2, S1–S3; *dfm1*Δ + Sec61-2, S1–S2). Grey indicates not detected. Most of the top-ranked differences arise from proteins detected in only one genotype and therefore represent presence/absence calls at low abundance rather than quantitative changes in binding. **C**. Rank-based enrichment test of functional categories, showing the median log_2_ fold-change of category members relative to all quantified proteins; positive values indicate higher abundance in *dfm1*Δ + Sec61-2. Category size is given in parentheses. *P < 0.05; **FDR < 0.05 across categories. No category reached significance after correction, and the ERAD/ubiquitin–proteasome, chaperone/heat-shock and prion/aggregation-prone categories were unchanged.

### In dfm1Δ cells, aggregated misfolded membrane proteins are hyperubiquitinated

Our previous studies showed that an ERAD-M substrate, Hmg2, carrying mutations in both ubiquitination sites (K6R and K357R) had significant decrease in polyubiquitination levels (Gardner & Hampton, 1999) and did not elicit growth stress in *dfm1Δ* cells, although Hmg2-K6R or double mutant Hmg2-K6RK357R was still detected in the aggregated fraction (**Fig. S2A, B**). This suggested that growth stress is associated with ubiquitination of accumulated substrates rather than with aggregation itself. We therefore examined the ubiquitination state of misfolded substrates in the absence of Dfm1.

We performed an *in vivo* ubiquitination assay (Neal et al., 2019), in which Sec61-GFP or Sec61-2-GFP was immunoprecipitated with anti-GFP antibody and probed for their ubiquitination levels using an anti-Ub antibody. In *dfm1Δ* cells with empty vector (EV), misfolded Sec61-2-GFP showed increased ubiquitination compared with normally folded Sec61-GFP (**Fig. 1F, G**), which is consistent with increased substrate ubiquitination when retrotranslocation is impaired. Notably, addback of retrotranslocation-deficient Dfm1*-5Ashp* mutant, which retains chaperone-like activity, markedly reduced Sec61-2-GFP ubiquitination levels, despite failing to restore retrotranslocation (**Fig. 1F, G**). These findings suggest that Dfm1’s chaperone-like activity can limit substrate ubiquitination independently of its retrotranslocation activity.

To characterize Ub chain linkages on Sec61-GFP and Sec61-2-GFP, we analyzed the immunoprecipitated substrates for K48- and K63-linked polyubiquitin. Sec61-2-GFP expressed in *dfm1Δ* cells showed an increased signal for K48-linked chains, which are commonly associated with proteasomal degradation (**Fig. 1H**). The signal for K63-linked chains, which participate in signaling pathways such as the DNA damage response, was not increased in *dfm1Δ* cells (**Fig. 1H**). Together, these results demonstrate that in the absence of Dfm1, Sec61-2-GFP accumulates with K48-linked polyubiquitin chains.

To determine where polyubiquitinated species accumulate, we fractionated whole-cell lysates into microsomal (**P**) and cytosolic (**C**) fractions and probed each fraction with an anti-Ub antibody. In *dfm1Δ* cells expressing misfolded Sec61-2-GFP, polyubiquitin signal was enriched in the microsomal fraction relative to the cytosolic fraction and decreased upon addback of Dfm1-*5Ashp* (**Fig. S2D**). In *dfm1Δ* cells expressing normally folded Sec61-GFP, the polyubiquitin signal was similar between the two fractions (**Fig. S2C**).

**Supplementary Figure S2.**
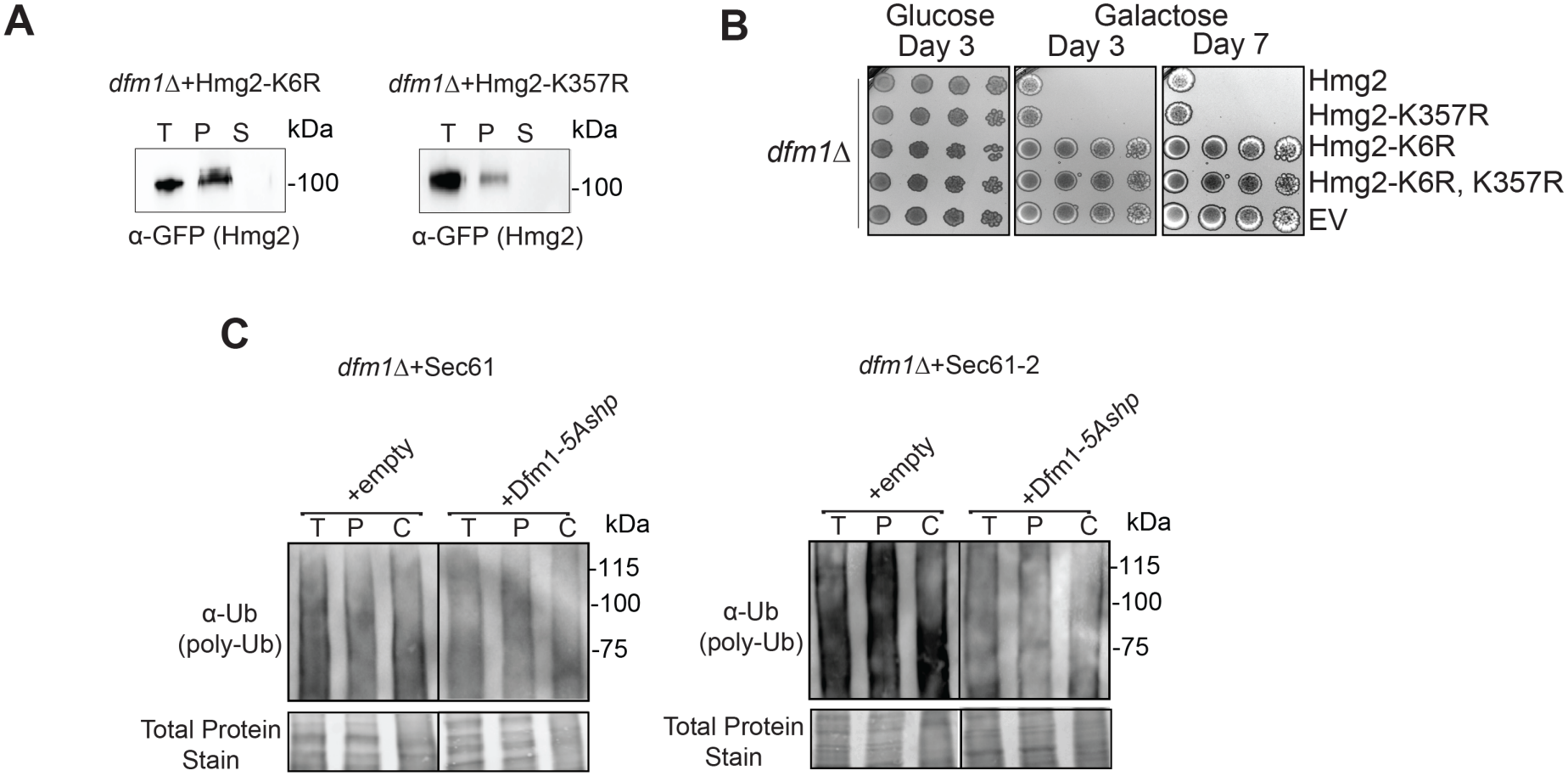
Substrate ubiquitination state and the distribution of polyubiquitin between cytosol and membrane. **A**.Growth of *dfm1Δ* cells expressing Hmg2, Hmg2-K6R, or Hmg2-K357R assessed by substrate toxicity assay on glucose or galactose-containing plates, imaged after 3 days (glucose and galactose) and 7 days (galactose). Performed in three biological replicates, each with two technical replicates (N = 3). **B**.Detergent solubility of the ubiquitination-site mutants Hmg2-K6R (left) and Hmg2-K6R, K357R (right) in *dfm1*Δ cells. T, total; P, pellet; S, supernatant; blotted with anti-GFP. **C**.Polyubiquitin distribution in *dfm1*Δ cells expressing folded Sec61, with empty vector or DFM1*-5Ashp*. T, total; P, pellet (membrane); C, cytosol. Blotted with anti-ubiquitin; total protein stain served as loading control. **D**.As in (B), for *dfm1*Δ cells expressing misfolded Sec61-2. Polyubiquitin accumulates in the membrane fraction and is reduced by addback of DFM1*-5Ashp*.

### In dfm1Δ cells, expression of misfolded integral membrane proteins depletes the free ubiquitin pool

Depletion of the free Ub pool has been associated with several diseases, including ataxia, Alzheimer’s disease, and Parkinson’s disease (Park & Ryu, 2021). We hypothesized that in the absence of Dfm1, ERAD-M and ERAD-C substrates accumulate, aggregate, and become increasingly ubiquitinated, acting as a Ub sink and depleting the free Ub pool. Because the free Ub pool is essential for cellular processes such as protein quality control, the DNA damage response, and cell division, this depletion may contribute to growth stress (Park & Ryu, 2021).

We used immunoblotting to measure free Ub levels in *dfm1Δ* cells expressing ERAD membrane substrates. Addback of Dfm1-*5Ashp* significantly increased monomeric Ub levels in *dfm1Δ* cells expressing the ERAD-M substrates Sec61-2-GFP or Pdr5*-HA, or the ERAD-C substrate Ste6*-GFP (**Fig. 2B-D**). As expected, addback of Dfm1-*5Ashp* did not alter monomeric Ub levels in *dfm1Δ* cells expressing normally folded Sec61-GFP (**Fig. 2A**). These results show that loss of Dfm1 expressing ERAD membrane substrates significantly depletes the free Ub pool and the chaperone-like activity of Dfm1-*5Ashp* is sufficient to restore this pool.

**Figure 2.**
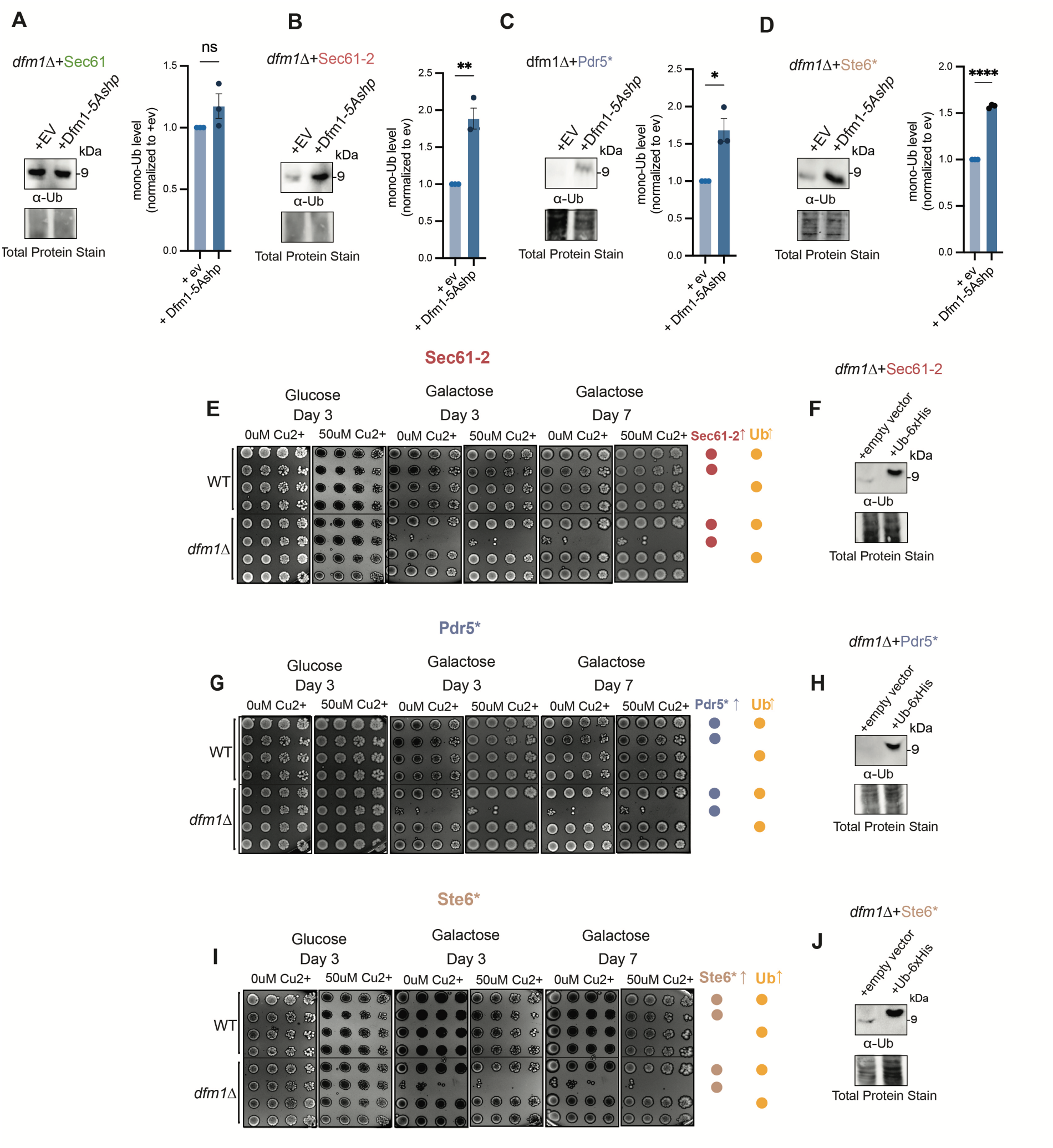
Dfm1 chaperone activity restores the free ubiquitin pool in cells expressing misfolded ERAD membrane substrates and overexpression of monomeric ubiquitin rescues dfm1Δ-induced growth stress. **A**.Free monomeric ubiquitin in *dfm1*Δ cells expressing folded Sec61, with empty vector (+EV) or DFM1*-5Ashp*. Lysates were resolved by SDS-PAGE and immunoblotted with anti-ubiquitin and total protein stain served as loading control. Monomeric ubiquitin was quantified by densitometry, normalized to total protein stain and expressed relative to the +EV condition. **B**.As in (A), for *dfm1*Δ cells expressing misfolded Sec61-2. **C**.As in (A), for *dfm1*Δ cells expressing Pdr5*. **D**.As in (A), for *dfm1*Δ cells expressing Ste6*. For all panels, bars represent mean ± SEM from N = 3 biological replicates with individual replicates overlaid; significance was assessed by two-tailed Student’s *t*-test. ns, not significant; *P < 0.05, **P < 0.01, ****P < 0.0001. **E**.Growth of WT and *dfm1*Δ cells carrying *GAL*pr-*SEC61-2-GFP* or empty vector together with *CUP1*pr-*Ub* or empty vector, assessed by substrate toxicity assay. Five-fold serial dilutions were spotted onto glucose or galactose-containing plates, each at 0 or 50 µM Cu^2+^ to control *CUP1*pr-driven ubiquitin expression, and imaged after 3 days (glucose and galactose) and 7 days (galactose). Substrate and ubiquitin induction for each row are indicated at right. Performed in three biological replicates, each with two technical replicates (N = 3). **F**.Free monomeric ubiquitin in *dfm1*Δ cells expressing Sec61-2, with empty vector or Ub-6xHis. Lysates were immunoblotted with anti-ubiquitin and total protein stain served as loading control. Performed in three biological replicates (N = 3). **G**.As in (A), for cells expressing *GAL*pr-*PDR5*-HA*. **H**.As in (B), for *dfm1*Δ cells expressing *GAL*pr-*PDR5*-HA*. **I**.As in (A), for cells expressing *GAL*pr-*STE6*-GFP*. **J** As in (B), for *dfm1*Δ cells expressing *GAL*pr-*STE6*-GFP*.

### Overexpression of monomeric ubiquitin rescues growth stress in dfm1Δ cells

Thus far, our results demonstrate that loss of Dfm1 causes misfolded membrane substrates to aggregate and become hyperubiquitinated at the ER membrane, which contributes to the depletion of the free monomeric Ub pool. If depletion of this pool is the source of the growth defect, restoring monomeric Ub should relieve it. We tested whether supplying additional Ub is sufficient to rescue growth.

Monomeric Ub was expressed from the copper-inducible CUP1 promoter in WT and *dfm1*Δ cells expressing ERAD-M substrates Pdr5* and Sec61-2 or the ERAD-C substrate Ste6* and cells were plated on 2% dextrose (substrate repressed) or 2% galactose (substrate induced) containing 0 or 50 µM copper. Ub overexpression rescued growth in *dfm1*Δ cells expressing ERAD-M (Sec61-2, Pdr5*) and ERAD-C (Ste6*) substrates (**Fig. 2E, G, I**), where we also observed increased free monomeric Ub levels in the corresponding strains (**Fig. 2F, H, J**). Thus, increasing the free Ub pool is sufficient to restore growth in *dfm1*Δ cells expressing misfolded membrane proteins. We also noted that the CUP1 construct was leaky: Ub was overexpressed even in the absence of added copper. The rescue is therefore attributable to the presence of the Ub construct rather than to copper induction.

### Overexpression of the deubiquitinase Ubp6 rescues growth stress in dfm1Δ cells

Proteasome-associated deubiquitinases (DUBs) remove Ub chains from substrates before those substrates are translocated into the proteolytic chamber, returning monomeric Ub to the free pool rather than allowing it to be destroyed along with its substrate (**Fig. 3A**) (Suresh et al., 2020). We selected Ubp6 because it is a well-characterized proteasome-associated deubiquitinase (Wu et al., 2020). Earlier work from our laboratory showed that expression of the ERAD-M substrate Hmg2 in *ubp6Δ* cells induced growth stress, phenocopying *dfm1Δ* cells (Kandel et al., 2023). Consistent with this, *dfm1Δubp6Δ* double mutants displayed a growth defect on plates containing 5 mM DTT, which induces ER stress, indicating that DFM1 and UBP6 interact genetically and act in parallel pathways (**Fig. 3B**). We tested whether overexpressing Ubp6 rescues *dfm1Δ*-induced growth stress by replenishing the free Ub pool. *dfm1Δ* cells expressing ERAD-M substrates Sec61-2 and Pdr5* or the ERAD-C substrate Ste6*, with or without Ubp6 overexpression, were plated on 2% dextrose (substrate repressed) or 2% galactose (substrate induced). Notably, Ubp6 overexpression rescued the growth defect in each background, restoring *dfm1*Δ cells to growth comparable to wild type (**Fig. 3C–E**).

**Figure 3.**
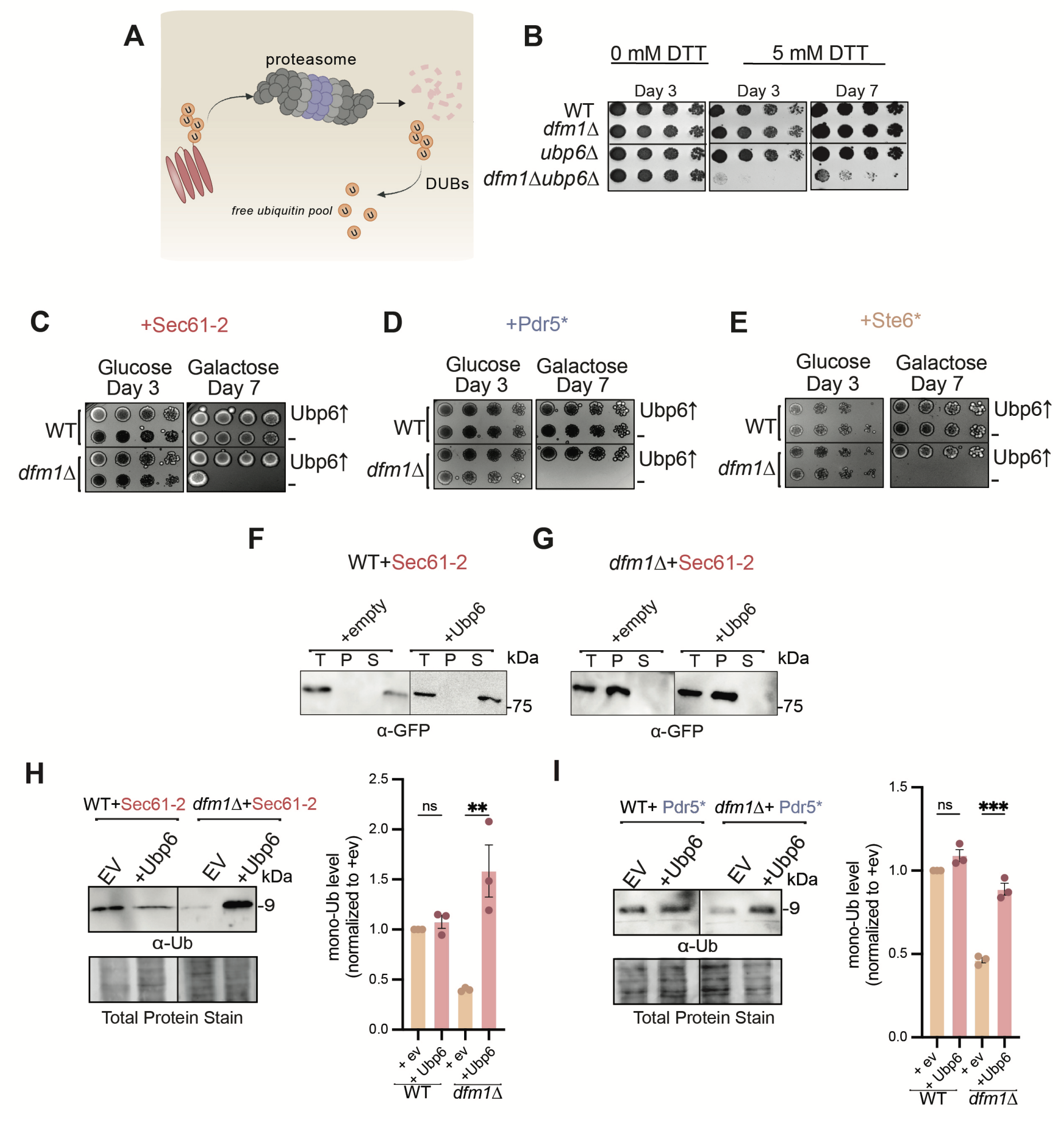
Overexpression of the deubiquitinase Ubp6 rescues dfm1Δ-induced growth stress and restores free ubiquitin levels. **A**.Schematic of ubiquitin recycling during proteasomal degradation. A polyubiquitinated misfolded substrate is delivered to the 26S proteasome, where proteasome-associated deubiquitinases (DUBs) cleave the polyubiquitin chain en bloc prior to or during substrate translocation. The substrate is degraded to short peptides within the 20S core particle, while the released unanchored chain is disassembled into monomeric ubiquitin by cytosolic DUBs, replenishing the free ubiquitin pool for subsequent rounds of conjugation. **B**.Growth of WT, *dfm1*Δ, *ubp6*Δ and *dfm1*Δ *ubp6*Δ cells, assessed by substrate toxicity assay. Five-fold serial dilutions were spotted onto YPD plates with or without 5 mM DTT and imaged after 3 and 7 days. Performed in three biological replicates, each with two technical replicates (N = 3). **C**.Growth of WT and *dfm1*Δ cells expressing Sec61-2, with or without Ubp6 overexpression, assessed by substrate toxicity assay on glucose and galactose-containing plates and imaged after 3 and 7 days respectively. Performed in three biological replicates, each with two technical replicates (N = 3). **D**.As in (C), for cells expressing Pdr5*. **E**.As in (C), for cells expressing Ste6*. **F**.Detergent solubility assay of Sec61-2 in WT cells carrying empty vector or *UBP6*. T, total; P, pellet; S, supernatant. Blotted with anti-GFP. Performed in three biological replicates (N = 3). **G**.As in (F), for *dfm1*Δ cells. Sec61-2 remains in the pellet fraction with Ubp6 overexpression, showing that overexpression of Ubp6 restores growth without resolving the aggregates. **H**.Free monomeric ubiquitin in WT and *dfm1*Δ cells expressing Sec61-2, with empty vector or *UBP6*. Blotted with anti-ubiquitin and total protein stain served as loading control. Bars represent mean ± SEM from N = 3 biological replicates; significance was assessed by one-way ANOVA with Tukey’s multiple-comparison test. ns, not significant; **P < 0.01. **I**.As in (H), for cells expressing Pdr5*. ns, not significant; ***P < 0.001.

We wanted to determine whether this rescue in growth defect reflected a reduction in substrate aggregation. Notably, Ubp6 overexpression did not alter the partitioning of normally folded Sec61 and misfolded Sec61-2, where Sec61 remained in the nonaggregated soluble fraction and Sec61-2 remained in the aggregated pellet fraction in *dfm1Δ* cells (**Fig. 3F, G**). Free monomeric Ub, by contrast, was substantially restored in *dfm1Δ* cells expressing either Sec61-2 or Pdr5* upon Ubp6 overexpression (**Fig. 3H, I**). Ubp6 therefore relieves growth stress by replenishing the free Ub pool rather than by resolving the aggregates, indicating that Ub availability, and not the aggregated state of the substrate itself, is the source of the growth defect.

### Heterologous expression of human Derlins in S. cerevisiae rescues dfm1Δ-induced growth stress and depletion of free ubiquitin pool

Dfm1 has three human homologs: Derlin-1, Derlin-2, and Derlin-3 (**Fig. 5A**). Derlin-1 and Derlin-2 contain a SHP box that directly recruits VCP/p97, whereas Derlin-3 lacks this motif (Agarwal et al., 2026). We previously showed that heterologously expressed mammalian Derlin-1 and Derlin-2 have chaperone-like activity in *dfm1Δ* yeast, rescuing aggregation of the misfolded ERAD-M substrate Hmg2 (Kandel et al., 2023), but do not restore retrotranslocation (Nejatfard et al., 2021b). Moreover, mammalian Derlins have been shown to target the multispanning membrane protein cystic fibrosis transmembrane conductance regulator (CFTR) and its cystic fibrosis–associated variant, CFTR-F508Δ for ERAD (Nejatfard et al., 2021b; Sun et al., 2006). We asked whether heterologous expression of either substrate impairs yeast growth and whether mammalian Derlins exhibit chaperone-like activity by preventing their aggregation. To that end, we expressed wild-type CFTR or its misfolded, disease-associated mutant CFTR-F508Δ in *dfm1Δ* cells together with Derlin-1, Derlin-2, or an empty vector, and plated the cells on medium containing 2% dextrose or 2% galactose to repress or induce substrate expression, respectively. Derlin-1 and Derlin-2 each restored the growth of *dfm1Δ* cells expressing either substrate, whereas cells carrying the EV failed to grow under inducing conditions (**Fig. S3A**). Derlin expression also restored substrate solubility: in cells harboring the EV, CFTR partitioned into the pellet fraction, whereas with Derlin-1 or Derlin-2 addback, it was recovered in the soluble fraction (**Fig. S3B**). Thus, human Derlin-1 and Derlin-2 exhibit chaperone-like activity in yeast by preventing CFTR aggregation and alleviating growth stress.

To determine whether the rescue of substrate aggregation extended to the free Ub pool, we measured free monoubiquitin levels in *dfm1Δ* cells with addback of human Derlin-1 or Derlin-2 or EV. Both Derlins restored free monoubiquitin levels in cells expressing both CFTR and CFTR-F508Δ (**Fig. S3C**). Together, these findings suggest that human Derlin-1 and Derlin-2 share Dfm1’s ability to prevent substrate aggregation and maintain the free Ub pool.

**Supplementary Figure S3.**
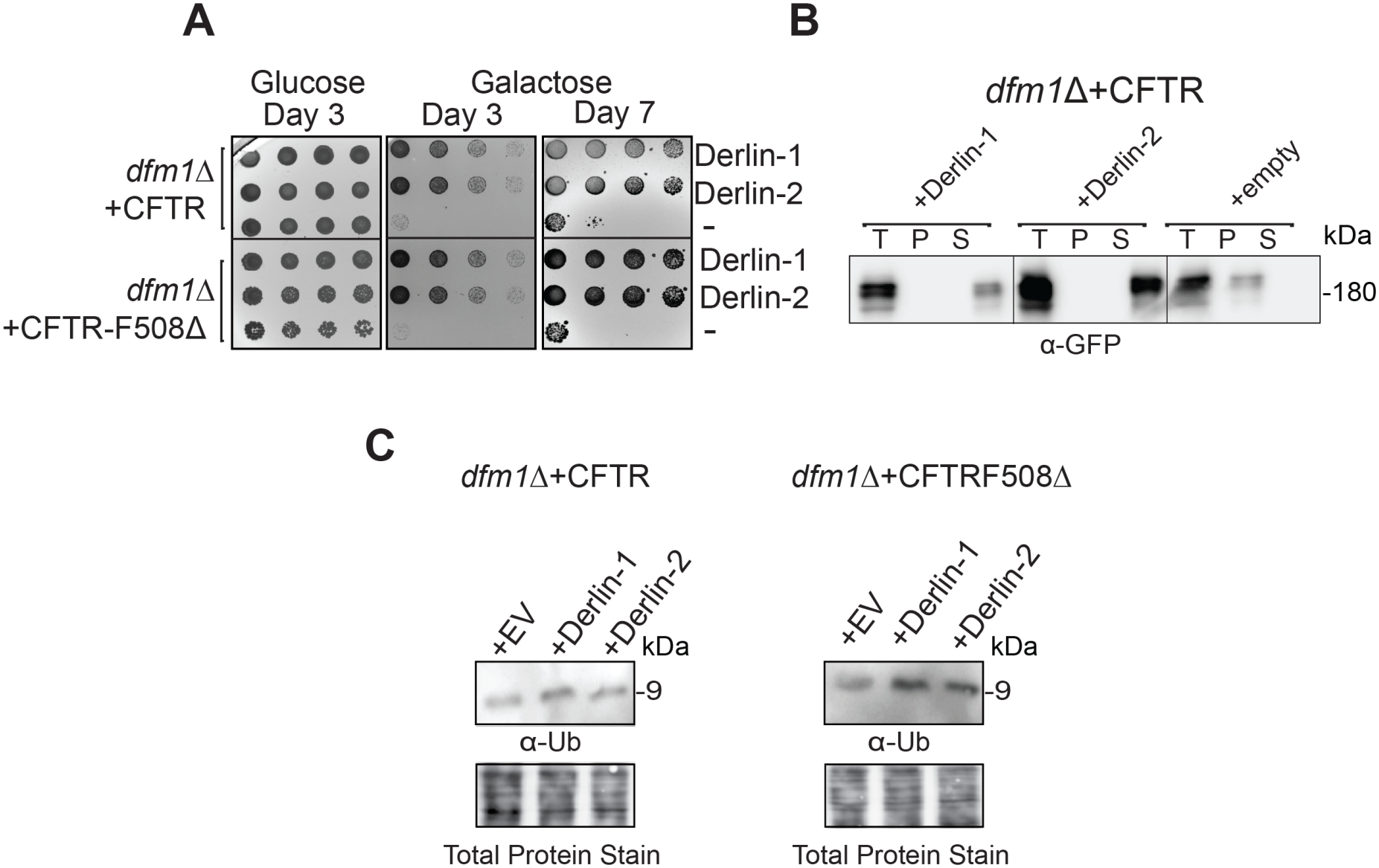
Heterologous expression of human Derlins rescues growth stress, aggregation and ubiquitin depletion caused by CFTR in yeast. **A**.Growth of *dfm1*Δ cells expressing CFTR (top) or CFTR-F508del (bottom) together with Derlin-1, Derlin-2 or empty vector, assessed by dilution assay. Five-fold serial dilutions were spotted onto glucose- or galactose-containing plates and imaged after 3 days (glucose and galactose) and 7 days (galactose). Performed in three biological replicates, each with two technical replicates (N = 3). **B**.Detergent solubility of CFTR in *dfm1*Δ cells expressing Derlin-1, Derlin-2 or empty vector. T, total; P, pellet; S, supernatant; blotted with anti-GFP. **C**.Free monomeric ubiquitin in *dfm1*Δ cells expressing folded CFTR (left) or misfolded CFTR-F508del (right), with empty vector, Derlin-1 or Derlin-2. Anti-ubiquitin (~9 kDa); total protein stain served as loading control.

### Dfm1 functions as an ATP-independent holdase in vitro

Our *in vivo* studies suggest that Dfm1’s chaperone-like activity prevents aggregation and hyperubiquitination of ERAD membrane substrates. Molecular chaperones can act as holdases, which prevents aggregation, or as disaggregases, which use ATP to resolve existing aggregates (Hartl et al., 2011). Because the Dfm1-*5Ashp* mutant cannot recruit the Cdc48 yet retains this activity, we hypothesized that Dfm1 functions as a holdase. To test whether Dfm1 functions as a holdase, we reconstituted purified recombinant Sec61-2 into POPC liposomes with wild-type Dfm1 or Dfm1-*5AShp*. We also used Dfm1-*WA* as a negative control, in which the conserved arginine in the Loop 1 WR motif is replaced with alanine. We previously showed that this mutation disrupts substrate interaction and impairs both retrotranslocation and chaperone-like activity *in vivo* (Nejatfard et al., 2021b).

To test whether Dfm1 and Sec61-2 can be reconstituted into the same membrane, we expressed wild-type Dfm1, Dfm1-*5ASh*p, Dfm1-*WA*, and Sec61-2 in *S. cerevisiae*, purified them from DDM/CHS-solubilized membranes by utilizing affinity chromatography. Wild-type Dfm1, Dfm1-*5AShp*, and Sec61-2 each eluted as a single, symmetric peak during size-exclusion chromatography, whereas the Dfm1-WA preparation showed a polydisperse profile. Coomassie staining and immunoblotting showed that all four purified proteins migrated at their expected molecular weights (**Fig. 4A–B & Fig. S4A-D**). We then co-reconstituted Sec61-2 with each Dfm1 variant into POPC liposomes at a 1:1 molar ratio by detergent removal with Bio-Beads. Sec61-2 and each Dfm1 variant co-floated in the membrane-containing fractions of a Nycodenz gradient (**Fig. 4C**). To test whether the proteins occupied the same vesicles, we captured intact proteoliposomes on Ni^2+^–NTA beads via His-tagged Dfm1. Myc-tagged Sec61-2 was recovered in the bead-bound fraction with each Dfm1 variant, and both proteins remained in the unbound fraction in the no-bead control (**Fig. 4D**).

**Figure 4.**
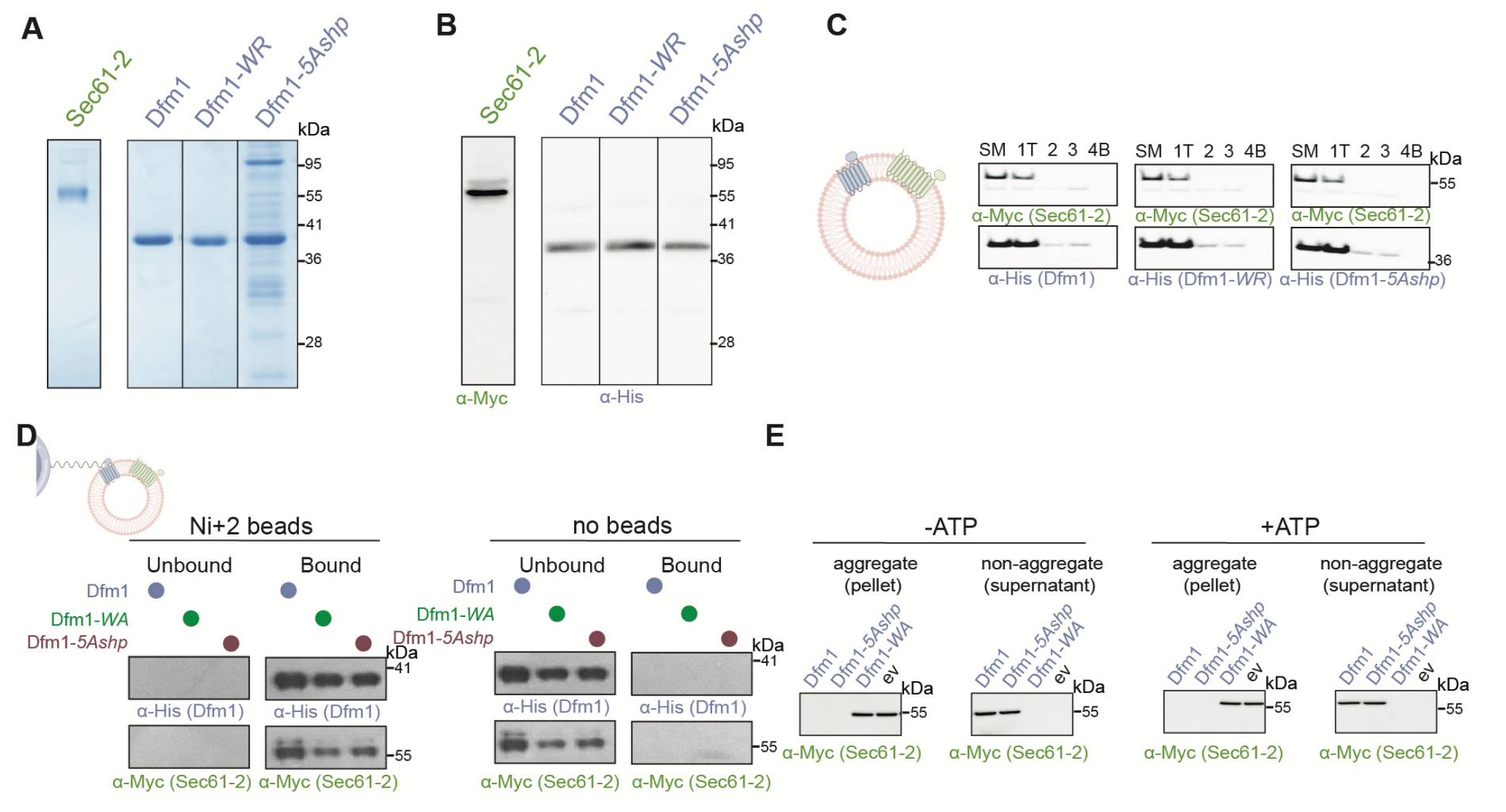
Dfm1 prevents aggregation of a membrane-embedded client in reconstituted proteoliposomes, independently of ATP. **A**.Coomassie-stained SDS-PAGE of purified Sec61-2–Myc and Dfm1-6×His variants (Dfm1, Dfm1-WR, Dfm1-*5Ashp*) following affinity purification and size-exclusion chromatography. Representative of three independent protein preparations (N = 3). **B**.Immunoblot of the same preparations probed with anti-myc (Sec61-2) and anti-His (Dfm1 variants). Representative of three independent protein preparations (N = 3). **C**.Nycodenz flotation of proteoliposomes co-reconstituted with Sec61-2–Myc and each Dfm1 variant. SM, starting material; fractions 1T (top) through 4B (bottom) collected from the gradient and immunoblotted with anti-myc (Sec61-2, upper) and anti-His (Dfm1, lower). Both proteins are recovered in the top fraction, indicating membrane association. Representative of three independent reconstitutions (N = 3). **D**.Intact proteoliposomes captured on Ni-NTA magnetic beads via the Dfm1 His tag, with unbound and bound fractions immunoblotted for anti-His (Dfm1) and anti-myc (Sec61-2). Representative of three independent protein preparations (N = 3). **E**. Aggregation assay. Proteoliposomes containing Sec61-2–Myc together with wild-type Dfm1, Dfm1-*5Ashp*, Dfm1-WR, or reconstituted without Dfm1 were incubated in the absence (left) or presence (right) of ATP, solubilized in DDM, and separated by centrifugation into aggregated (pellet) and non-aggregated (supernatant) fractions; both were immunoblotted with anti-Myc. Representative of three independent reconstitutions (N = 3).

To assess holdase activity, we incubated Sec61-2 liposomes containing wild-type Dfm1, Dfm1-*5AShp*, Dfm1-*WA*, or Sec61-2 alone with or without added ATP. We then solubilized the vesicles in DDM and separated soluble and aggregated Sec61-2 by centrifugation. Sec61-2 was recovered in the nonaggregate (S) fraction with wild-type Dfm1 or Dfm1-*5AShp* and in the aggregate (P) fraction with Dfm1-*WA* or Sec61-2 alone (**Fig. 4E**). The same partitioning pattern was observed with and without added ATP. Because Dfm1-*5AShp* cannot recruit Cdc48, its activity in this assay shows that Dfm1 can prevent Sec61-2 aggregation independently of Cdc48 recruitment and ATP addition. Notably, Dfm1-*WA* failed to prevent aggregation, which is consistent with previous findings where its chaperone-activity function is abolished. These findings identify an intrinsic holdase activity of Dfm1 that is separable from its role in Cdc48-dependent ERAD retrotranslocation.

**Supplementary Figure 4.**
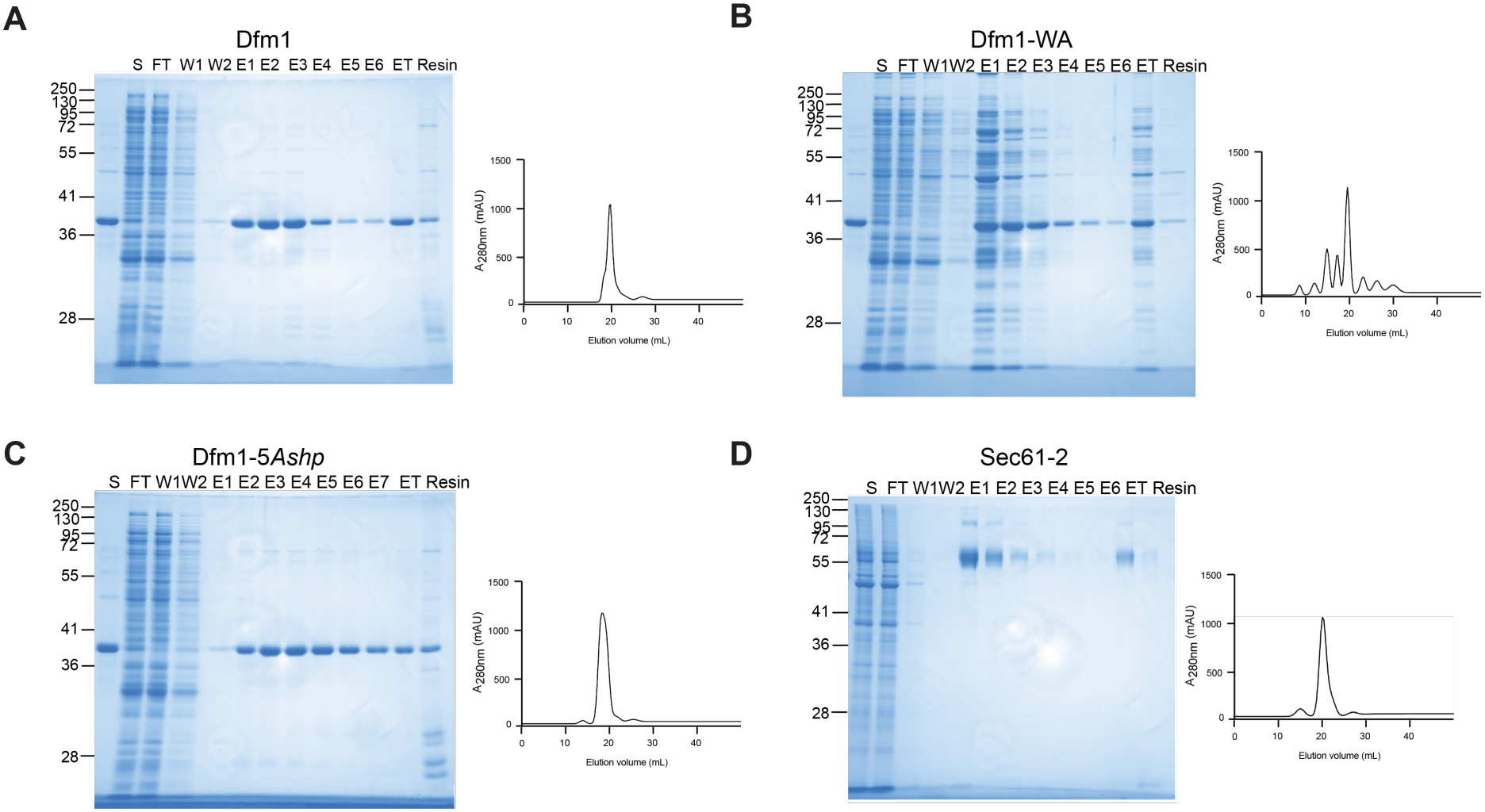
Dfm1, Dfm1-WA, and Dfm1-5AShp purify as monodisperse species by Ni-NTA affinity chromatography, while Sec61-2 purifies by GFP-affinity chromatography and TEV cleavage. **A**.Coomassie-stained SDS-PAGE of the Dfm1-6×His purification from solubilized yeast microsomes (S, cleared; FT, Ni-NTA flow-through; W1–W2, imidazole washes; E1–E6, elution fractions; ET, pooled eluate; Resin, post-elution resin). Right, size-exclusion chromatogram (A280 vs. elution volume) of the pooled eluate, showing a single, symmetric peak consistent with a monodisperse preparation. **B**.As in (A), for the Dfm1-WA mutant. SDS-PAGE shows substantial co-purifying protein in the elution fractions relative to wild-type Dfm1, and the corresponding SEC trace resolves into multiple overlapping peaks, indicating a polydisperse preparation. **C**.As in (A), for the Dfm1-5AShp mutant, which elutes from Ni-NTA affinity resin and size-exclusion chromatography as a single symmetric species comparable to wild-type Dfm1. **D**.Coomassie-stained SDS-PAGE and size-exclusion chromatogram of Sec61-2–myc, purified by GFP-affinity chromatography followed by on-resin TEV cleavage (S, cleared; FT, GFP-resin flow-through; W1–W2, washes; E1–E6, TEV-elution fractions; ET, pooled eluate; Resin, post-elution resin). Sec61-2 elutes as a single, symmetric peak.

### Derlin TKO HEK293 cells show decreased proliferation, increased aggregate burden, and depleted free ubiquitin, all restored by individual Derlins

Our yeast studies enabled us to dissect how protein aggregation triggers growth stress and to define Dfm1’s role in this process. We wanted to extend these findings to mammalian cells, where they may have greater physiological and disease relevance. We used Derlin-1, Derlin-2, and Derlin-3 single-knockout HEK293 cells, along with a Derlin triple-knockout (TKO) line, which was provided by Dr. Hideki Nishitoh’s laboratory (University of Miyazaki) (Kadowaki et al., 2015, 2018), to ask whether Derlin loss reproduces the growth and Ub phenotypes observed in yeast.

We first monitored cell growth by live-cell imaging over six days. Derlin TKO cells grew substantially more slowly than wild-type cells, reaching approximately 40% of wild-type confluence by the end of the time course (**Fig. 5B**). To determine whether this reflects reduced proliferation, we measured EdU incorporation, which labels cells in S phase at single-cell resolution. TKO cells showed significantly fewer EdU-positive cells than wild-type, and ectopic expression of Derlin-1, Derlin-2, or Derlin-3 individually restored EdU incorporation to levels indistinguishable from wild-type (**Fig. 5C**). Expression of each paralog is therefore independently sufficient to restore proliferative capacity.

**Figure 5.**
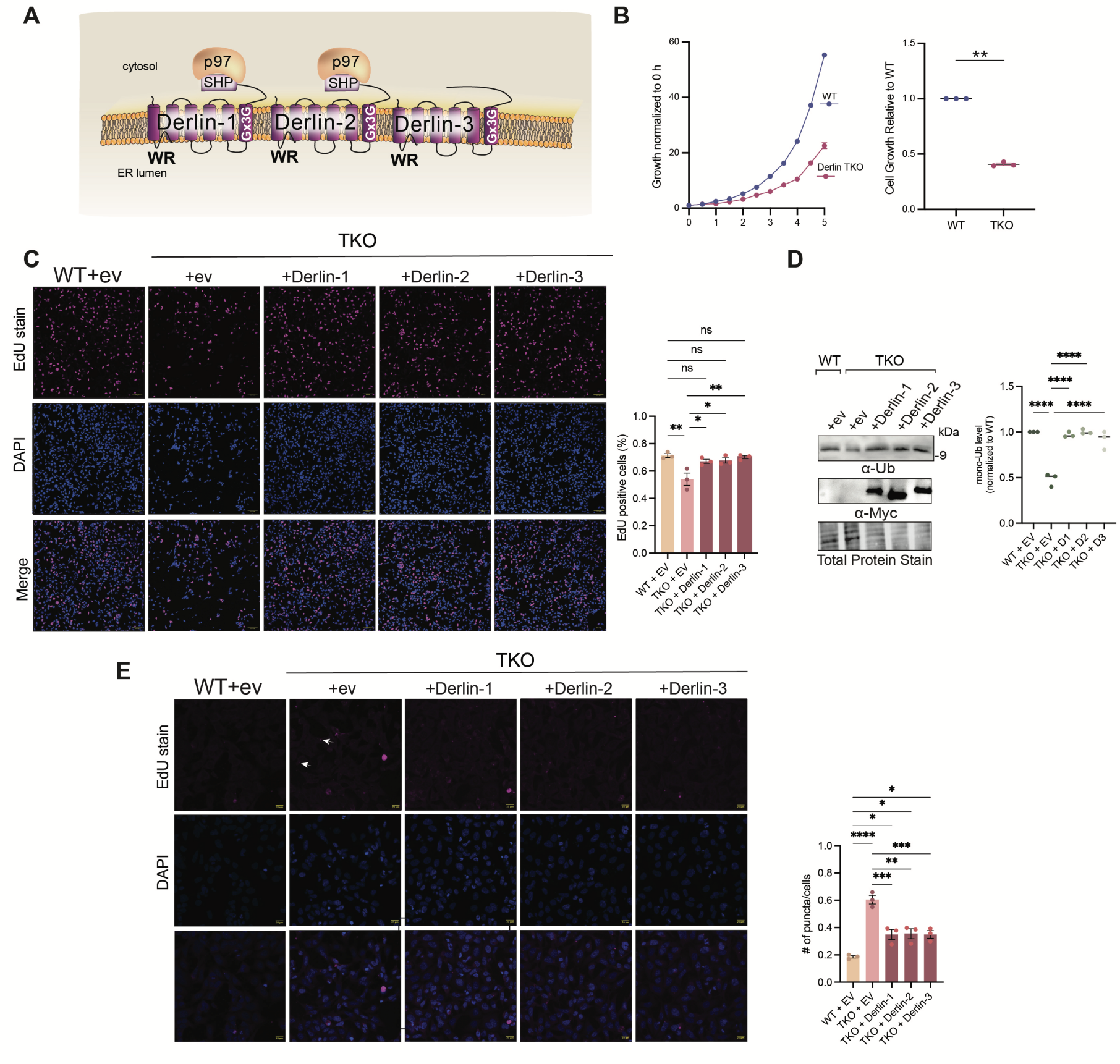
Derlin TKO HEK293 cells show impaired proliferation, depleted free ubiquitin and increased protein aggregation. **A**.Schematic of the mammalian Derlin proteins at the ER membrane. Derlin-1, Derlin-2 and Derlin-3 each contain six transmembrane domains with conserved WR and GxxxG motifs. Derlin-1 and Derlin-2 carry a cytosolic SHP box that recruits p97, which Derlin-3 lacks. **B**.Proliferation of WT and Derlin TKO HEK293 cells measured by live-cell confluence and normalized to the 0 h value (left). Growth at endpoint relative to WT is quantified at right. N = 3 independent experiments; significance by two-tailed Student’s *t*-test. **P < 0.01. **C**.EdU incorporation in WT cells carrying empty vector and TKO cells expressing empty vector, Derlin-1, Derlin-2 or Derlin-3. Cells were pulsed with EdU for 2 h, fixed, stained and imaged; the fraction of EdU-positive nuclei was scored from 40 cells per condition across N = 3 independent experiments. Representative EdU, DAPI and merged images are shown at left. One-way ANOVA with Tukey’s multiple-comparison test. ns, not significant; *P < 0.05, **P < 0.01. Scale bar, 100 µm. **D**.Free monomeric ubiquitin in WT cells carrying empty vector and TKO cells expressing empty vector, Derlin-1, Derlin-2 or Derlin-3. Blotted with anti-ubiquitin and anti-Myc to detect the ectopic Derlins; total protein stain served as loading control. Quantification is normalised to WT. N = 3 biological replicates; one-way ANOVA with Tukey’s multiple-comparison test. ****P < 0.0001. **E**.Proteostat staining of the same five conditions as in (C) and (E). Cells were fixed, stained with Proteostat aggresome detection reagent and imaged by confocal microscopy; puncta per cell were quantified from 30 cells across N = 3 independent experiments. One-way ANOVA with Tukey’s multiple-comparison test. *P < 0.05, ****P < 0.0001. Scale bar, 20 µm.

Because our yeast studies linked growth stress to depletion of the free monomeric Ub pool, we asked whether this depletion also occurs in Derlin-deficient cells. Notably, free Ub levels were reduced in all three single-knockout lines and were lowest in the TKO line (**Fig. S5A**), consistent with contributions from all three paralogs. Ectopic expression of Derlin-1, Derlin-2, or Derlin-3 in the TKO background restored free Ub to near wild-type levels (**Fig. 5D**), mirroring the rescue of proliferation by the same constructs. If the reduced free Ub pool reflects hyperubiquitination of ERAD substrates retained at the ER, we would expect more Ub conjugates at the ER membrane. We therefore isolated ER membrane fractions from WT and Derlin TKO HEK293 cells and measured polyubiquitin levels. Because proteasomes continuously clear Ub conjugates, we analyzed cells with and without MG132, which inhibits proteasomal degradation and allows conjugates to accumulate. MG132 treatment increased polyubiquitin in the ER membrane fractions of both genotypes, with markedly greater accumulation in TKO cells (**Fig. S5B**). This is consistent with a model in which ubiquitinated ER proteins in TKO cells draw down the free Ub pool, as we observed in yeast.

In yeast, every misfolded ERAD membrane substrate we tested aggregates in the absence of Dfm1, and addback of Dfm1 shifted each substrate to the nonaggregated, soluble fraction. We wanted to determine whether Derlin loss increases aggregate burden in human cells, and whether Derlin add-back reverses it. Cells were stained with Proteostat, a dye that fluoresces upon binding protein aggregates(Shen et al., 2011). TKO cells showed markedly more Proteostat-positive puncta than wild-type cells, and re-expression of any single Derlin reduced puncta to near wild-type levels (**Fig. 5E**). Together, these results indicate that loss of Derlins depletes the free Ub pool and increases aggregate burden, and that expression of each paralog is independently sufficient to restore Ub levels, proliferative capacity, and prevent aggregation.

**Supplementary Figure S5.**
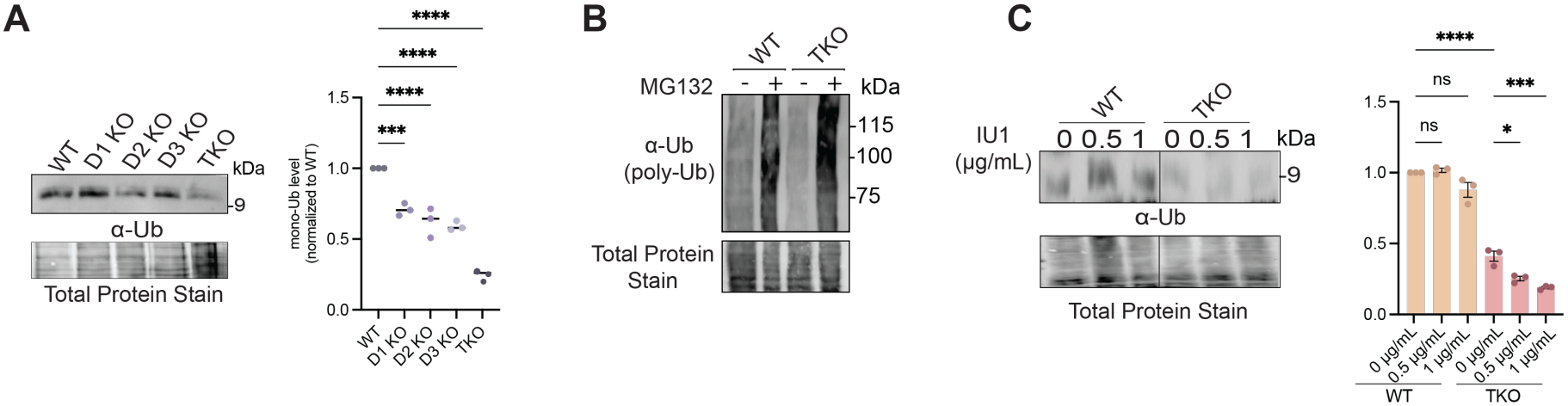
Polyubiquitin accumulates in the ER membrane fraction of Derlin TKO cells. **A**.ER membrane fractions isolated from WT and Derlin TKO HEK293 cells, treated with or without the proteasome inhibitor MG132, immunoblotted with anti-ubiquitin to detect polyubiquitin conjugates; total protein stain served as loading control. Following MG132 treatment, polyubiquitin accumulated to a greater extent in the TKO membrane fraction than in wild type. **B**.Free monomeric ubiquitin of WT and Derlin TKO HEK293 cells treated with 0, 0.5 or 1 µg/mL of the USP14 inhibitor IU1, immunoblotted with anti-ubiquitin; total protein stain served as loading control. Quantification shows monomeric ubiquitin band intensity normalized to [total protein stain WT cells without IU1; bars represent mean ± [SEM/ from N = 3 biological replicates with individual replicates overlaid; one-way ANOVA with Tukey’s multiple-comparison test. ns, not significant, *P < 0.05, **P < 0.01, ****P < 0.0001. **C**.Free monomeric ubiquitin in WT, Derlin-1, Derlin-2 and Derlin-3 single-knockout and triple-knockout (TKO) HEK293 cells. Blotted with anti-ubiquitin; total protein stain served as loading control. Quantification is normalised to WT. N = 3 biological replicates; one-way ANOVA with Tukey’s multiple-comparison test. ***P < 0.001, ****P < 0.0001.

### TKO cells are sensitive to perturbations to free ubiquitin pool

To further examine the link between free Ub availability and cell growth, we treated WT and TKO cells with IU1, a small-molecule inhibitor of USP14 (Lee et al., 2010), the human homolog of yeast Ubp6 (Hanna et al., 2006). USP14 removes Ub chains from substrates before their degradation; inhibiting this activity can therefore reduce the free Ub pool (P. C. Chen et al., 2009b). We first asked whether IU1 depletes free Ub. In WT cells, neither 0.5 nor 1 µg/mL IU1 significantly altered free monoubiquitin levels. TKO cells began at approximately 40% of the WT level and were further depleted by IU1 in a dose-dependent manner, reaching roughly 25% and 20% of the untreated WT level at 0.5 and 1 µg/mL, respectively (**Fig. S5C**). Thus, WT cells maintained measurable free Ub under these conditions, whereas Derlin-deficient cells did not.

We next determined whether this difference was reflected in growth. We treated cells with 0, 0.5, or 1 µg/mL IU1 and monitored growth by live-cell imaging over six days. Because the genotypes differ in basal growth, we normalized each to its own untreated control (**Fig. 6A**). The growth response was consistent with the Ub measurements: IU1 had little effect on WT growth, while the same doses further depleted free Ub and suppressed growth in TKO cells. Together, these results support a threshold model in which WT cells have enough free Ub to buffer partial USP14 inhibition, whereas Derlin-deficient cells begin with a smaller pool. Further depletion may push the TKO cells below the level needed to sustain growth.

**Figure 6.**
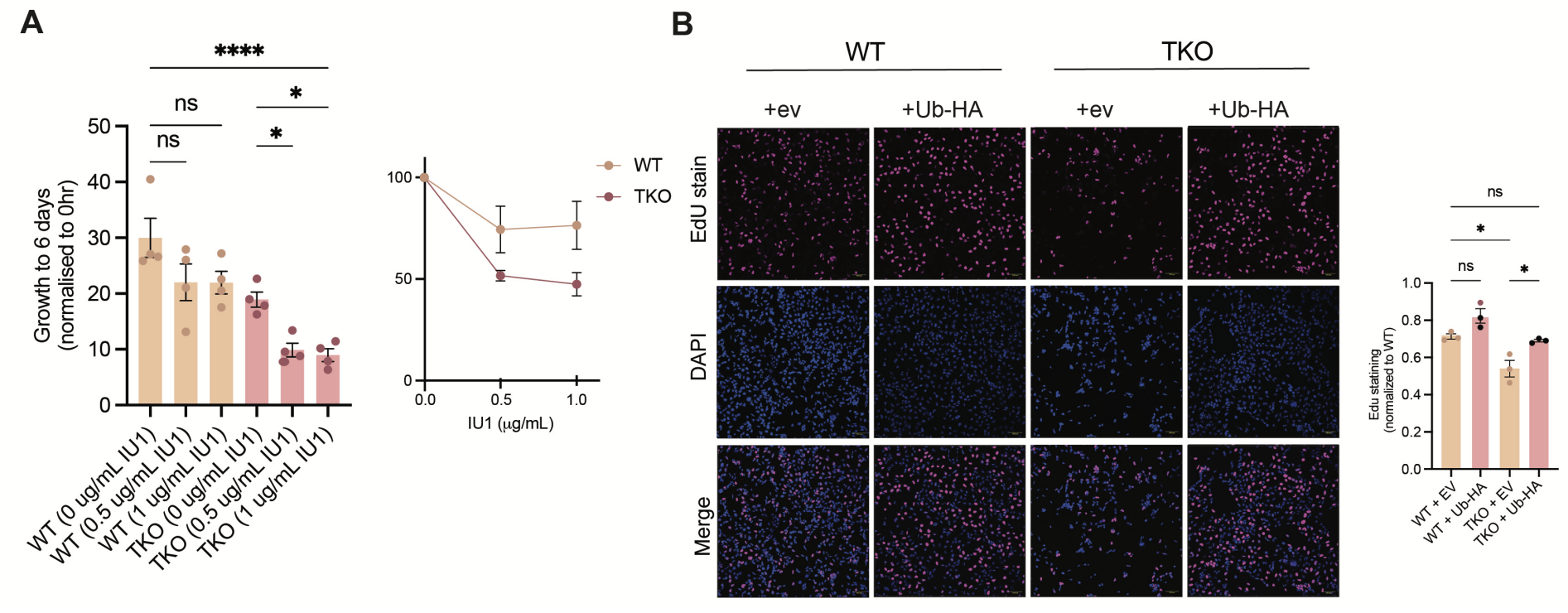
TKOs are sensitive to IU1 inhibition and Ub overexpression rescues proliferative defect in Derlin TKO HEK293T cells. **A**.WT and Derlin TKO HEK293 cells were treated with 0, 0.5 or 1.0 µg/mL of the USP14 inhibitor IU1 and confluence was measured by live-cell imaging every hour for five days. Left, growth at six days expressed as fold change in confluence relative to the 0 h value; bars represent mean ± SEM with individual replicates overlaid, and each dose was compared with the vehicle control of the same genotype by one-way ANOVA with Tukey’s multiple-comparison test (ns, not significant; **P < 0.01). Right, the same data expressed as a percentage of each genotype’s own vehicle control, which separates sensitivity to IU1 from the difference in basal growth rate between the lines. **B.Ubiquitin overexpression increases EdU incorporation in Derlin TKO cells**. Experiment as in (C), except that WT and TKO cells were transfected with empty vector (+ev) or HA-tagged ubiquitin (+Ub-HA) before EdU labelling. Representative EdU (magenta), DAPI (blue) and merged images are shown at left. One-way ANOVA with Tukey’s multiple-comparison test. ns, not significant; *P < 0.05, **P < 0.01. Scale bar, 100 µm.

To test whether limited Ub availability contributes to the growth defect of TKO cells, we expressed HA-tagged ubiquitin (Ub-HA) in WT and TKO cells, using EV as a control, and measured EdU incorporation as a readout of proliferation (**Fig. 6B**). TKO + EV cells incorporated EdU at approximately 70% of the WT + EV level, consistent with the proliferation defect measured by live-cell imaging (**Fig. 5B**) and by EdU in the Derlin add-back experiment (**Fig. 5C**). Notably, Ub-HA expression raised EdU incorporation in TKO cells by roughly 40%, restoring it to a level comparable to WT + EV (**Fig. 6B**). Thus, Ub availability limits proliferation specifically in the absence of Derlins, and restoring Ub is sufficient to rescue the growth defect. This places Ub depletion upstream of impaired proliferation rather than as a parallel consequence.

### Derlin-deficient cells expressing misfolded substrates show reduced free ubiquitin and proliferation

We wanted to determine whether the substrate-induced depletion of free Ub observed in yeast lacking Dfm1 also occurs in mammalian cells lacking Derlins. We compared WT and Derlin TKO cells expressing two ERAD substrates with distinct topologies: CFTR, a multispanning integral membrane protein, and NHK-QQQ, a nonglycosylated form of the luminal null Hong Kong variant of α1-antitrypsin (Hirao et al., 2006). Expression of NHK-QQQ did not significantly alter free monoubiquitin levels in WT cells. In TKO cells, however, NHK-QQQ expression significantly reduced free monoubiquitin relative to the TKO + EV, and levels in TKO cells expressing NHK-QQQ were significantly lower than in WT cells expressing the same substrate (**Fig. 7A**).

**Figure 7.**
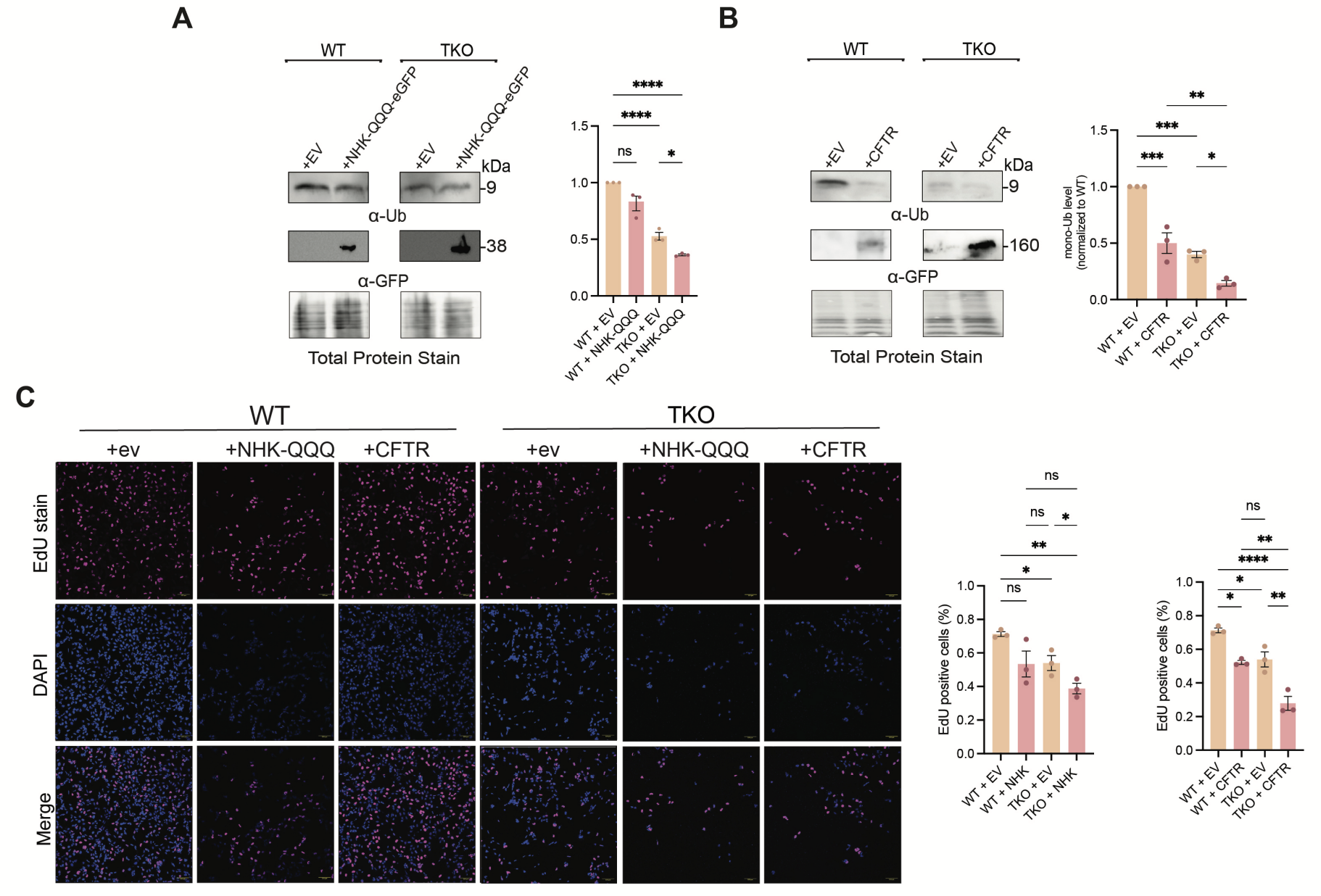
Mammalian Derlins are required to maintain free ubiquitin in cells expressing misfolded client substrates. **A**.Free monomeric ubiquitin in WT and Derlin TKO HEK293 cells expressing empty vector or NHK-QQQ-eGFP. Lysates were resolved by SDS-PAGE and immunoblotted with anti-ubiquitin and with anti-GFP to detect NHK-QQQ-eGFP; total protein stain served as loading control. Quantification shows monomeric ubiquitin band intensity; bars represent mean ± SEM from N = 3 biological replicates with individual replicates overlaid; one-way ANOVA with Tukey’s multiple-comparison test. ns, not significant; *P < 0.05. **B**.Same as (A) except WT and Derlin TKO HEK293 cells expressing CFTR or EV. Quantification is normalized to WT + EV; bars represent mean ± SEM from N = 3 biological replicates with individual replicates overlaid; one-way ANOVA with Tukey’s multiple-comparison test. ns, not significant; *P < 0.05, **P < 0.01, ****P < 0.0001. Scale bar, 100 µm. **C**.EdU incorporation in WT and Derlin TKO HEK293 cells expressing empty vector (EV), NHK-QQQ-eGFP or CFTR. Cells were pulsed with EdU for 2 h, fixed, stained and imaged. Representative EdU (magenta), DAPI (blue) and merged images are shown at left. The fraction of EdU-positive nuclei was scored from 40 cells per condition across N = 3 independent experiments. Quantification is plotted separately for NHK-QQQ-eGFP (left) and CFTR (right); both plots share the WT + EV and TKO + EV controls from the same experiment. Bars represent mean ± SEM with individual replicates overlaid; one-way ANOVA with Tukey’s multiple-comparison test. ns, not significant; *P < 0.05, **P < 0.01, ****P < 0.0001. Scale bar, 100 µm.

CFTR behaved differently where monoubiquitin levels were already reduced in WT cells expressing CFTR compared to EV and exhibited the lowest monoubiquitin levels in TKO cells expressing CFTR (**Fig. 7B**). There was increased steady-state levels of CFTR in TKO cells compared to wild-type cells, consistent with impaired Derlin-dependent substrate degradation (**Fig. 7B**). We next asked whether free Ub depletion was accompanied by reduced proliferation, measured by EdU incorporation. NHK-QQQ did not significantly reduced EdU incorporation in wild-type cells but did reduce it in TKO cells relative to the TKO + EV. CFTR reduced EdU incorporation in wild-type cells and further reduced it in the TKO background (**Fig. 7C**). Overall, luminal substrate perturbs Ub availability and proliferation only in the absence of Derlins, whereas the multispanning membrane substrate does so even when Derlins are present and considerably more severely when they are not.

### Derlin deficiency reduces free ubiquitin in the frontal cortex of conditional knockout mice

Thus far, our results identify a shared ubiquitin-homeostasis defect in yeast and human cells. In yeast, loss of Dfm1 causes misfolded membrane substrates to aggregate and become hyperubiquitinated at the ER membrane, depleting the free monomeric Ub pool. Derlin TKO HEK293 cells similarly grow slowly, accumulate aggregates, and have reduced free Ub, and these phenotypes are rescued by addback of any one Derlin paralog. Consistent with Ub availability being limiting, TKO cells are hypersensitive to the USP14 inhibitor IU1 despite having a basal division rate indistinguishable from wild-type.

To determine whether this defect also occurs *in vivo*, we examined conditional Derlin knockout mice. Previous work showed that Nestin-Cre-mediated deletion of either *Derl1* or *Derl2* impairs postnatal brain development, causes motor-control deficits, and reduces neurite outgrowth *in vitro* and *in vivo* (Sugiyama et al., 2021). Whether Ub homeostasis is also disrupted in these mice has not been examined. Accordingly, we analyzed the frontal cortex, cerebellum, hippocampus, and striatum from *Derl1*f/f and *Derl1*NesCre mice and from *Derl2*f/f and *Derl2*NesCre mice, probing lysates for Derlin-1, Derlin-2, monomeric Ub, and actin. Derlin-1 expression was detected in all four *Derl1*f/f animals but was undetectable in all four *Derl1*NesCre animals, confirming efficient deletion (**Fig. 8A**). Similarly, Derlin-2 was detected in *Derl2*f/f lysates but was absent from all *Derl2*NesCre animals (**Fig. 8B**). Notably, in the frontal cortex of *Derl1*NesCre mice, free Ub was 0.77-fold that of the floxed controls, a downward trend corresponding to a 23% reduction that did not reach statistical significance (**Fig. 8A**). In *Derl2*NesCre mice, free Ub was 0.60-fold that of controls, a significant 39% reduction (**Fig. 8B**). The non-targeted paralog was detected in each knockout: Derlin-2 levels were unchanged between *Derl1*f/f and *Derl1*NesCre animals, whereas Derlin-1 was reduced in *Derl2*NesCre animals (**Fig. 8A, B**). This reduction of Derlin-2 in Derlin-2 KO mice could attribute to significant reduction in free ubiquitin levels in this background. By contrast, the cerebellum, hippocampus, and striatum showed no significant differences between genotypes (data not shown). Thus, conditional deletion of *Derl2* significantly reduces free Ub in the frontal cortex, while deletion of *Derl1* produced a non-significant reduction. Together, these findings extend the Ub-homeostasis defect observed in yeast and cultured human cells to the mammalian brain and reveal regional specificity, with the clearest effect in the frontal cortex. The reduction following *Derl2* deletion approaches that is observed after loss of all three Derlins in HEK293 cells, suggesting that Derlin paralogs may have limited redundancy in this tissue. These results identify altered Ub homeostasis as a potential additional consequence of Derlin deficiency.

**Figure 8.**
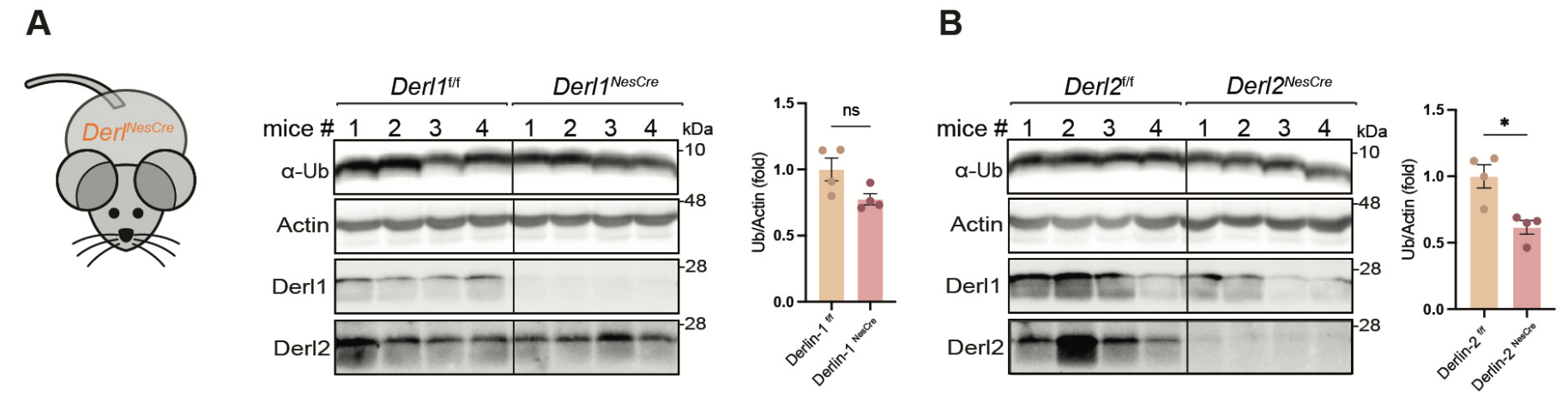
Loss of Derlin-2 reduces free ubiquitin in the frontal cortex. **A**. Representative immunoblots of free ubiquitin (α-Ub), actin, Derlin-1 and Derlin-2 in frontal cortex lysates from control (*Derl1*f/f) and CNS-specific knockout (*Derl1*NesCre) mice, four animals per genotype (4-weeks-old). Actin served as loading control. Free ubiquitin was quantified by densitometry, normalised to actin and expressed relative to the control group. Data are mean ± SEM with each point representing one mouse; significance by unpaired two-tailed Student’s *t*-test. ns, not significant (P = 0.077). **B**. As in (A), for control (*Derl2*f/f) and knockout (*Derl2*NesCre) mice. P = 0.014.

## Discussion

Protein misfolding and the resulting aggregation are deleterious to cells, yet the mechanisms by which protein aggregates cause toxicity remain incompletely understood. Our previous work identified yeast and mammalian Derlins as key mediators of misfolded protein homeostasis and as ERAD retrotranslocation factors for ERAD-M and ERAD-C substrates (Neal et al., 2018; Nejatfard et al., 2021b). We also found that Derlin loss promotes the aggregation of misfolded ERAD-M and ERAD-C substrates, while having no detectable effect on misfolded ERAD-L substrates (Kandel et al., 2023). This selectivity suggests that Derlins have a chaperone-like activity for preventing the aggregation of misfolded membrane proteins.

Interestingly, the retrotranslocation and chaperone-like activities are separable functions of the yeast Derlin Dfm1: the Dfm1-*5Ashp* mutant is defective in retrotranslocation but still retains its chaperone-like activity. We now demonstrate this activity directly with purified components: reconstituted into liposomes where Dfm1 prevents client aggregation in an ATP-independent manner. We further showed that this aggregation is associated with growth toxicity in yeast, although the mechanism linking aggregation to impaired growth remains unknown.

We sought to further define how aggregated misfolded substrates cause cellular toxicity in *dfm1Δ* cells. We found that aggregated ER membrane substrates become hyperubiquitinated, depleting the pool of free monomeric Ub. In retrospect, several of our earlier observations anticipated this finding. RNA sequencing of *dfm1Δ* cells expressing misfolded membrane substrates revealed upregulation of *RPN4*, which encodes a transcription factor that induces proteasome subunit gene expression in response to increased proteasome demand (Kandel et al., 2023). This response points to strain on the ubiquitin–proteasome system, rather than aggregation alone. Separately, deletion of individual deubiquitinases in cells expressing misfolded substrates phenocopied *dfm1Δ*, consistent with the idea that both perturbations impair the recycling of Ub to the free pool (Kandel et al., 2023). We directly examined the Ub pool and found that aggregated misfolded membrane substrates act as a Ub sink in *dfm1Δ* cells. The ERAD-M substrate Sec61-2 becomes hyperubiquitinated with K48-linked polyubiquitin chains, coincident with depletion of free monomeric Ub. Notably, supplementing the free ubiquitin pool or overexpressing the deubiquitinase Ubp6 restored growth even though the substrates remained aggregated. These findings identify depletion of free Ub, rather than aggregation itself, as the cause of growth toxicity.

A particularly informative observation was that add-back of the retrotranslocation-deficient Dfm1-*5Ashp* mutant rescued the aggregation, ubiquitin-depletion, and hyperubiquitination phenotypes. How can a mutant that cannot retrotranslocate substrates nevertheless limit their ubiquitination? In our model, misfolded substrates remain ubiquitinated by Hrd1 or Doa10 in the presence of Dfm1-*5Ashp*, but they neither aggregate nor cause growth stress. This suggests that Dfm1’s holdase activity alone is sufficient to prevent Ub depletion. We propose two possible explanations. First, Dfm1-*5Ashp* may remain associated with Hrd1 and its adaptors, thereby limiting excessive ubiquitination on bound substrates. This model could be tested by identifying proteins associated with Dfm1-5Ashp and Derlin-3, which also lacks a Cdc48-recruiting SHP box. Second, Derlins may modulate the activity of E2 ubiquitin-conjugating enzymes. One possibility is that they act through the local lipid environment rather than through direct contact. A recent reconstitution study showed that the membrane-anchored E2 UBE2J2 senses lipid packing: in loosely packed membranes, membrane association impedes Ub loading and keeps the enzyme inactive, whereas tighter packing promotes an active conformation and interaction with E1 (Vrentzou et al., 2025). Because Derlins and related rhomboid pseudoproteases distort the surrounding bilayer, a substrate-engaged Derlin could locally alter lipid packing and thereby tune E2 activity. This model would place Derlins among the ERAD factors whose activity is shaped by the membrane environment in which they operate.

Yeast and mammalian cells differ in their sensitivity to Derlin loss. In yeast, free Ub depletion and substrate aggregation occurred only when a misfolded membrane protein was ectopically expressed; *dfm1Δ* cells showed no detectable phenotype in its absence. By contrast, Derlin TKO HEK293 cells showed depleted free Ub, increased aggregate puncta, and slowed growth under basal conditions, without exogenous substrate expression. Mammalian cells may therefore operate closer to the threshold at which Derlin loss becomes consequential. We propose two non-exclusive explanations. The first is substrate load. The mammalian membrane proteome is larger and more topologically complex than the yeast membrane proteome (Almén et al., 2009; Christianson & Ye, 2014), potentially generating greater endogenous flux of misfolded membrane proteins through ERAD. In the absence of Derlins, this flux may exceed the capacity of the remaining quality-control machinery, making exogenous substrate expression unnecessary to reveal the defect. The second is that Derlin loss may disrupt pathways that influence substrate burden, including lipid homeostasis. In mammals, Derlin loss in the central nervous system (CNS) impairs SREBP-2–driven cholesterol biosynthesis (Sugiyama et al., 2021), and ORMDL3, a regulator of sphingolipid synthesis, has been identified as a Derlin substrate (Scott et al., 2026). Changes in sphingolipid and sterol synthesis could alter bilayer properties, increasing membrane protein aggregation propensity. As such, Derlins link protein quality control with Ub and lipid homeostasis, and mammalian cells may be particularly dependent on these interconnected functions. Their loss may therefore leave mammalian cells less able than yeast cells to maintain cellular homeostasis.

We also demonstrated that Derlin TKO HEK293 cells were hypersensitive to further reductions in Ub availability. A low dose of the USP14 inhibitor IU1 that had little effect on WT growth reduced TKO growth to 30% of its vehicle-treated control. We interpret this difference as a threshold effect. Because TKO cells begin with a smaller free Ub pool, a given dose of IU1 may push them below the level needed to sustain growth, while WT cells retain sufficient reserve. In support of this, previous studies utilizing quantitative mass spectrometry approaches estimated that HEK293 cells contain approximately 8 × 10^7^ Ub molecules per cell, and 23% exists as free monoubiquitin (Kaiser et al., 2011). Thus, only about one-quarter of cellular Ub is unconjugated, leaving limited reserve when conjugation demand rises or recycling is inhibited. We propose that TKO cells, which already have less free Ub than WT cells, are pushed beyond this reserve by IU1 doses that WT cells can tolerate.

Ub availability may vary across cell types. Park and Ryu’s review reports that free Ub accounts for approximately 60% of total Ub in isolated and cultured neurons, and about 80% in mouse cortex (Park & Ryu, 2014a). This is consistent with our mouse data: CNS-specific deletion of *Derlin-2* significantly depleted free Ub in the cortex, while CNS-specific deletion of *Derlin-1* produced a downward trend. The cortex may require a particularly large free Ub pool to sustain high synaptic activity. Ubiquitin-dependent protein turnover helps synapses rapidly remodel their protein composition during neurotransmission. In addition, neurons are extreme in their spatial organization where synapses sit far from the soma, and protein turnover at these distal sites depends on locally available Ub rather than on resupply from the cell body. A chronic reduction in that reserve, such as we observe in Derlin-deficient cortex, would be expected to compromise protein turnover at distal sites first, where there is least capacity to buffer it, and may contribute to the impaired neurite outgrowth reported in these animals.

Together, our findings identify rhomboid pseudoprotease Derlins as regulators of Ub homeostasis, in addition to their established roles in protein quality control. This dual function has two potential implications. First, Derlins may be therapeutic targets in disorders where Ub homeostasis is altered. Derlins are frequently overexpressed across several cancer types (Gourkanti et al., 2025). Given our findings linking free ubiquitin availability to cell proliferation, we propose that elevated Derlin expression may help sustain proliferation in cancer cells by preserving the free ubiquitin pool. This hypothesis could be tested by depleting individual Derlin paralogs in cancer cell lines, measuring free monoubiquitin levels and proliferation, and determining whether restoring ubiquitin availability rescues any proliferation defect. These experiments would establish whether cancer cells depend on elevated Derlin expression to maintain ubiquitin homeostasis and assess the potential of Derlins as therapeutic targets. Second, they may influence the effectiveness of targeted protein degradation. PROTACs, molecular glues, and related approaches rely on ubiquitination and the ubiquitin–proteasome system, so their efficacy may depend in part on the size and maintenance of the free Ub pool (Békés et al., 2022). Targeting factors such as Derlins that preserve this pool could therefore serve as complementary targets.

## Materials and methods

### Plasmids and Strains

Plasmids used are in Table P1.

Yeast strains used are in Table S1.

### Animals

All mice were maintained under specific-pathogen-free conditions on a 12-h light/12-h dark cycle, with ad libitum access to food. Details regarding *Derl1f/f* mice, *Derl2f/f* mice, and Nestin-Cre transgenic mice [Tg(Nes-Cre)1Kag] have been described previously (Sugiyama et al., 2021). *Derl1f/f* and *Derl2f/f* mice were crossed separately with Nestin-Cre mice to generate *Derl1NesCre* and *Derl2NesCre* mice, respectively, as described previously (Sugiyama et al., 2021). Both male and female mice were used. Four-week-old mice were used for protein extraction from the frontal cortex. All animal experiments were approved by the Animal Research Committee of the University of Miyazaki (approval No. 2024-501-4) and conducted in accordance with institutional guidelines. The use of genetically modified mice was approved in accordance with the University of Miyazaki’s regulations for recombinant DNA experiments (approval No. 735-4). All efforts were made to minimize animal suffering and reduce the number of animals used.

### Yeast transformations

Strains were transformed with plasmid DNA using the standard LiOAc method, where 100 µl competent yeast cells were treated with 50 µg salmon sperm DNA, followed by addition of plasmid DNA. After resuspension in 40% PEG-TEL (4 parts 50% PEG to 1 part 5x TEL) for 40 minutes, cells were heat shocked at 42°C for 7 minutes and centrifuged at 3,000 rpm for 10 seconds. Upon completion, the PEG-containing supernatant was decanted and cell pellets were resuspended in 50 µl of dH2O. The suspensions were then plated on respective agar dropout plates. Successful transformants were validated via western blotting.

### Galactose Induction

Strains with galactose-inducible promoters were inoculated in appropriate selection media with 2% raffinose at 30oC until they reached an OD600 of 0.3-0.5. At this point, they were diluted to OD600 of 0.1-0.2 and induced by addition of 0.2% galactose. Once cells were grown to log phase, they were harvested and protein expression was validated via western blotting.

### Co-immunoprecipitation followed by proteomics

#### Sample Preparation

15 ODs of yeast cells grown to log phase (OD600 of 0.3-0.5) in appropriate selection media were pelleted and lysed in MF buffer with protease inhibitors (PIs) on ice using silica beads. Lysates were clarified to remove cell walls by centrifuging at 1500xg for 5 minutes. Clarified lysates were then centrifuged at 17,500xg for 10 minutes to isolate microsomes. Pellets containing microsomes were resuspended in 300 uL of MF buffer with PIs along with 700 uL IP buffer (500 mM NaCl, 50 mM Tris, 10 mM EDTA, 1.5% Tween-20, final pH 7.5) and solubilized for 1 hour at 4 degrees C with shaking. 100 uL of equilibrated GFP-trap beads (Chromotek, gta) were added to samples before incubating on a shaker overnight at 4 degrees C. The next day, samples were centrifuged at 2,500xg for 2 minutes to pellet beads and supernatant was aspirated. Beads were washed twice with IP buffer and once with IP wash buffer (50 mM NaCl, 10 mM Tris, final pH 7.5) before a final centrifugation at 2,500xg for 2 minutes. Beads were aspirated to dryness using a 28G needle and submitted to the UCSD Technology Sandbox for mass spectrometry analysis.

#### Proteomics Method

On-bead trypsin digestion was performed to the proteins bound to the beads. Digested peptides were acidified by 0.1% formic acid and analyzed by nanoLC-MS/MS with the DIA method. A Thermo Scientific Vanquish Neo UHPLC system (Buffer A: Water with 0.1% formic acid; Buffer B: 80% acetonitrile with 0.1% formic acid) was used to deliver a flow rate of 300 nL/min to a self-packed capillary C18 (ReproSil-Pur 120 C18-AQ, 1.9um) column (75um ID x 20cm long) with an integrated laser pulled spray tip. Peptides are eluted using a reverse phase gradient (0–1 min 1% B to 5% B, 1– 101 min 5% B to 30% B, 101–104 min 30% B to 60% B, 104–105 min 60% B to 99% B, 105–110 min 99% B). Mass Spectra are acquired on a Thermo Orbitrap Eclipse mass spectrometer operated in positive ion mode with a source temperature of 300°C and spray voltage of 2.1kV. DIA scans are employed with 86 isolation windows of 7 Da (400-1,000 Da), collision energy of 30, and a normalized AGC target of 1000%. The mass resolution is set at 120,000 for MS (profile mode) and 30,000 for MS/MS (centroid mode) scans, respectively. MS scans are performed for every 43 DIA MS/MS scans.

#### Raw Data Method

Raw data are analyzed in DIA-NN (version 2.3 Academia) (Demichev et al., 2020; Grossmann et al., 2026). The spectral library is generated from a UniProt yeast reference database (2024 release, 6,060 sequences) with common contaminant proteins. The default DIA-NN search parameters are used (Protein inference = “Genes”, Neural network classifier = “Single-pass mode”, Quantification strategy = “QuantUMS (high precision)”, Cross-run normalization = “RT-dependent”, Library Generation = “IDs, RT and IM Profiling” and Speed and RAM usage = “Optimal results”). Mass accuracy and MS1 accuracy are set to 0 for automatic inference. “No share spectra”, “Use isotopologues”, “Heuristic protein inference” and “MBR” are selected. “N-term M excision” is selected and 1 tryptic miscleavage is allowed.

#### Data Analysis

Protein-group intensities from the DIA-NN report were analysed in Python [version; pandas, NumPy, SciPy, statsmodels]. 82 entries from the contaminant library (serum proteins, keratins, trypsin, streptavidin, GFP) were removed, leaving 810 yeast protein groups. Intensities were log2-transformed and each sample was median-centred across the remaining proteins. Significance was calculated using a moderated two-sample t-test in which each protein’s pooled variance was shrunk toward the median variance of all tested proteins (prior degrees of freedom fixed at 4), with Benjamini–Hochberg correction. Plots and category analysis were created utilizing Claude.

### Substrate toxicity assay

Strains were grown at 30 degrees C in appropriate selection media with 2% dextrose or 2% raffinose (for galactose-inducible promoters) until they reached an OD600 of 0.3. 0.1 ODs were harvested, pelleted at 17,000 x g, and resuspended in dH20. A 5-fold serial dilution was then performed with each sample to obtain a gradient of 0.1 to 0.0000064 OD. An 8×6 pin was then used to plate cells on appropriate selection plates containing 2% dextrose or 2% galactose. Cells were grown at 30oC over 7 days and imaged on day 3 and day 7 to evaluate growth toxicity. All samples were in triplicates with technical replicates.

### Detergent solubilization assay

Yeast strains were grown to log phase of OD600 of 0.3-0.5 in appropriate selection media with 2% galactose to induce substrate expression. 15 ODs of cells were harvested, pelleted at 3,000 x g for 5 minutes, and resuspended and lysed in 200 uL MF buffer (20 mM Tris, 300 mM sorbitol, 100 mM NaCl, final pH 7.5) using silica beads. Lysates were clarified to remove cell walls by centrifuging at 2,000 x g for 5 minutes and 50 uL of lysate was kept as total fraction. Microsomes were then isolated from lysed samples through centrifugation at 15000 xg for 10 minutes and pellets were treated with 1% n-Dodecyl-β-d-Maltoside (DDM) detergent for 30 minutes at 4oC. Centrifugation at 17,000 xg for 30 minutes at 4oC resulted in aggregated membrane fractions becoming pelleted. The supernatant containing non-aggregated membrane fractions was treated with 20% trichloroacetic acid (TCA) on ice for 30 minutes to precipitate out proteins. The treated supernatant was then centrifuged at 17,000 xg for 20 minutes to pellet precipitated proteins. The collected fractions (total, aggregated pellets, and non-aggregated supernatants) were then resuspended in 2x urea sample buffer (8 M urea, 4% SDS, 1 mM DTT, 125 mM Tris, final pH 6.8) and heated at 55oC for 10 minutes. Samples were then resolved using 12% SDS-PAGE gels, transferred to nitrocellulose, and blocked with 5% milk in TBST. Primary anti-GFP (ABclonal, AE012, mouse, AB_2770402) was added to membranes in 1:1000 dilution in 2% milk and incubated on a shaker at 4oC overnight. Secondary goat anti-mouse (Biorad) conjugated with horseradish peroxidase (HRP) was added in 1:10,000 dilution in 2% milk to membranes and incubated at room temperature while shaking for 2 hours. Blots were imaged in the Biorad ChemiDoc using Clarity Western ECL Substrate (Biorad).

### *In vivo* ubiquitination assay

15 ODs of yeast cells grown to log phase (OD600 of 0.3-0.5) in appropriate selection media were pelleted and lysed in MF buffer with protease inhibitors (PIs) and deubiquitinase inhibitor N-ethyl-maleimide (NEM) on ice using silica beads. Lysates were clarified to remove cell walls by centrifuging at 2,000 x g for 5 minutes. 100 uL of clarified lysates were then combined with an equal volume of SUME denaturing buffer (1% SDS, 8 M Urea, 10 mM MOPS, 10 mM EDTA, final pH 6.8), along with 600 uL IP buffer (0.1% SDS, 150 mM NaCl, 15 mM Na2HPO4, 2% Triton-X, 10 mM EDTA, final pH 7.5) supplemented with PIs and NEM. A total of 15 uL of rabbit polyclonal anti-GFP antisera (R. Hampton, University of California San Diego) was added to samples for immunoprecipitation of GFP-tagged misfolded membrane substrates, before incubating on ice for 5 minutes and centrifuging at 14,000 x g for 5 mins. Samples were then incubated on a shaker overnight at 4 oC. 100 uL of equilibrated Protein-A sepharose beads (Cytiva CL-4B, 45-000-143) were added to samples the next day and incubated on a shaker for 3 hours at 4 oC. Protein A beads were washed twice with 500 uL of IP buffer and once with 1 mL of IP Wash buffer (50 mM NaCl, 10 mM Tris, final pH 7.5), aspirated to dryness and resuspended with 55 uL 2x urea sample buffer. Samples were heated at 55 oC for 10 mins and resolved using 8% SDS-PAGE gels. Gels were transferred to nitrocellulose and membranes were microwaved for 3 minutes before blocking in 10% FBS-TBST. Primary monoclonal anti-ubiquitin (Life Technologies, PI208772, mouse, AB_131600), anti-K48 (Sigma, ZRB2150, mouse, AB_2928997), or anti-K63 (Sigma, 05-1308, rabbit, AB_1587580) was added to membranes in 1:1000 dilution and incubated while shaking overnight at 4 oC. Secondary goat anti-mouse or anti-rabbit (Biorad) conjugated with HRP was added in 1:10,000 dilution and membranes were incubated while shaking at room temperature for 2 hours. Blots were imaged in the ChemiDoc using Clarity Western ECL.

### Free Ubiquitin Western Blot (Yeast)

3 ODs of yeast cells grown to log phase (OD600 0.3-0.5) in appropriate selection media were harvested and pelleted through centrifugation at 3000 x g for 5 mins. Pellets were resuspended in 100 uL of SUME buffer supplemented with PIs and lysed using silica beads. 100 uL of 2x urea sample buffer was added to lysed samples and they were heated at 65 oC for 10 mins. Samples were resolved using 18% SDS-PAGE gels and transferred to nitrocellulose. Total protein levels were stained for using Revert 700 (Licor, 926-11021) according to manufacturers instructions. Membranes were then microwaved for 3 minutes before blocking in 10% FBS-TBST and primary monoclonal anti-ubiquitin was added in 1:1000 dilution. Blots were placed on a shaker overnight at 4 degrees C. Secondary goat anti-mouse HRP was added in 1:10,000 dilution and membranes were incubated while shaking at room temperature for 2 hours. Blots were imaged in the ChemiDoc using Clarity Western ECL.

### Protein expression in yeast and membrane preparation

#### Strains, plasmids and growth

Dfm1-6×His, the Dfm1 mutants (Dfm1-WA-6×His and Dfm1-5Ashp-6×His) and GALpr-Sec61-2–myc–TEV–GFP were expressed in S. cerevisiae. Cells were transformed with the expression plasmids by the lithium acetate method (Gietz & Schiestl, 2007) and maintained on synthetic complete (SC) medium.

#### Membrane preparation

##### Purification of Dfm1-6×His

Membranes were diluted to 2–5 mg/mL total protein in solubilization buffer (50 mM HEPES pH 7.4, 300 mM KCl, 1 mM MgCl_2_, 1 mM TCEP, 1% (w/v) DDM, 0.1% (w/v) CHS, 30 mM imidazole) and solubilized for 60 min at 4 °C with gentle rotation.

Insoluble material was removed by centrifugation in 40,000 rpm, 30 min, 4 °C, and a sample of the cleared supernatant was kept for analysis (S). The supernatant was incubated for 60 min at 4 °C in batch with 1 mL His60 Ni Superflow resin (Clontech), then transferred to a gravity-flow column. The flow-through (FT) was collected, and the resin was washed with 20 column volumes (CV) of wash buffer (25 mM HEPES pH 7.4, 300 mM KCl, 1 mM MgCl2, 0.5 mM TCEP, 0.05% (w/v) DDM, 0.005% (w/v) CHS, 30 mM imidazole) (W1, W2). Dfm1-6×His and its mutants were eluted with wash buffer containing 400 mM imidazole and collected in 0.5 mL fractions (E1–E6; E1–E7 for Dfm1-*5Ashp*); elution was monitored by absorbance at 280 nm. Peak fractions were pooled (ET). A sample of the resin after elution was retained to assess residual bound protein (Resin).

##### Purification of Sec61-2–myc by GFP-affinity chromatography and TEV cleavage

Membranes containing Sec61-2–myc–TEV–GFP were prepared as above and solubilized for 60 min at 4 °C in solubilization buffer lacking imidazole (50 mM HEPES pH 7.4, 300 mM KCl, 1 mM MgCl2, 1 mM TCEP, 1% (w/v) DDM, 0.1% (w/v) CHS). Insoluble material was removed by centrifugation (42,000 rpm, 30 min, 4 °C), and the supernatant was incubated with GFP-Trap agarose (ChromoTek) for 2 h at 4 °C in batch before transfer to a gravity-flow column. The flow-through (FT) was collected and the resin was washed with 20 CV of wash buffer (25 mM HEPES pH 7.4, 300 mM KCl, 1 mM MgCl2, 0.5 mM TCEP, 0.05% (w/v) DDM, 0.005% (w/v) CHS) (W1, W2). Sec61-2 was released by on-column cleavage with His_6_-TEV protease at a 1:20 (w/w) protease-to-target ratio in wash buffer, overnight (14–16 h) at 4 °C. The myc tag lies upstream of the TEV site, so cleavage releases Sec61-2–myc while GFP remains bound to the resin. Released protein was collected in 0.5 mL fractions (E1–E6) and pooled (ET); the resin was retained for analysis (Resin).

##### Liposome preparation

###### Flotation assay

Reconstitution reactions were adjusted to 40% (w/v) Nycodenz in RB, transferred to the bottom of a centrifuge tube, and overlaid with steps of 30%, 20%, 10% and 0% Nycodenz in RB. Gradients were centrifuged at 200,000 × g for 4 h at 4 °C in a swinging-bucket rotor. Fractions were collected from the top and analysed by SDS-PAGE and immunoblotting with anti-His (Dfm1) and anti-myc (Sec61-2).

###### Vesicle-capture assay

Intact proteoliposomes were incubated with 25 µL Ni-NTA magnetic beads for 1 h at 4 °C with gentle rotation in RB containing 10 mM imidazole to suppress non-specific binding. Unbound material was collected, and the beads were washed three times with 10 bed volumes (250 µL) of the same buffer, each wash performed with gentle inversion for 5 min at 4 °C. Bound material was recovered by boiling the beads in SDS sample buffer. Bound and unbound fractions were immunoblotted for anti-His (Dfm1) and anti-myc (Sec61-2).

###### Tissue Culture

HEK293 wild-type, Derlin-1 knockout, Derlin-2 knockout, Derlin-3 knockout, and triple knockout cells were a generous gift from Dr. Hideki Nishitoh from the University of Miyazaki. Cells were grown in 10% FBS-DMEM high glucose media at 37 degrees C 5% CO2.

###### Transfection

300,000 cells were seeded into 6-well plates and the next day, were transfected with 1 ug of plasmid DNA using 4 uL of Lipofectamine 3000 reagent and 2 uL P3000 reagent (Invitrogen). Cells were grown for 24 hours and harvested for processing.

###### Incucyte growth curves

1600 HEK wildtype or triple knockout cells were seeded in a 24-well plate and allowed to settle overnight at 37 degrees C. The following day, the plate was moved to the Incucyte SX counter to image for confluence every 3 hours for 6 days. Confluence was normalized to the 0 hour timepoint for every sample. For treated cells, IU1 inhibitor (Sigma Aldrich, 662210) dissolved in DMSO was added to cells at the 0 hour time point at 0.5 or 1 ug/mL. DMSO was added as a vehicle control.

###### Free Ubiquitin Western Blot (Tissue culture)

Cells were washed with PBS, scraped off plates, and centrifuged at 2000 xg for 5 minutes. Pellets were resuspended in cell lysis buffer (RIPA (Thermo Fisher), 2.5 mM MgCl2, 5 mM EDTA, 10% protease inhibitors (Sigma)) and sonicated at 20% power for 10 seconds. Lysates were then incubated on ice for 30 minutes, protein concentrations were determined using Pierce Bicinchoninic Acid Protein kit, and 1x Laemmli buffer was added to normalized samples. 30 µg of protein from each sample were resolved by 18% SDS-PAGE gels and transferred to a nitrocellulose membrane. Total protein levels were stained for using Revert 700 (Licor, 926-11021) according to manufacturers instructions. Membranes were blocked for 30 minutes at room temperature using 5% milk before 1:1000 of primary P4D1 anti-ubiquitin (Santa Cruz Biotechnology, sc-8017, mouse, AB_628423) was added to blots in 2% milk. Expression of substrates NHK-QQQ-eGFP and CFTR were probed using mouse anti-GFP (ABclonal, AE012, mouse, AB_2770402) and anti-CFTR (Cystic Fibrosis Foundation, anti-NBD2, mouse, 570) antibodies respectively. Blots were incubated at 4 degrees C overnight while shaking. Secondary goat anti-mouse HRP conjugate was added to blots in 2% milk for 2 hours at room temperature while shaking. Blots were imaged using Clarity ECL substrate in the Chemidoc.

###### Staining

HEK cells at 70-80% confluence seeded on imaging plates were fixed for 30 minutes at room temperature using 4% paraformaldehyde and washed with PBS. Cells were treated for 30 mins at 4C with shaking with a cell permeabilization buffer (Proteostat kit 10x Assay Buffer, 10% Triton-X100, 0.5 M EDTA) and washed with PBS. The Proteostat ® dye (Enzo, 51035) along with a DAPI stain (Thermo Fisher Scientific, D1306) were added to cells and they were incubated for 30 mins at 4oC shielded from light with shaking. Cells were washed and kept in PBS until ready for imaging. Imaging was performed using the Ti2-E inverted microscope (Nikon) using DAPI and TRIT-C lasers at a 20x objective. All samples were in triplicates.

###### Analysis

Images were analyzed using ImageJ. Puncta that exceeded background intensity were quantified, followed by quantification of DAPI-positive cells within a field of view. Percent ratios were obtained by dividing puncta numbers by and divided by DAPI-positive cells.

###### Staining

HEK cells at 70-80% confluence seeded on imaging plates were incubated with 10 uM of EdU working solution from the Click-iT Plus EdU imaging kit (Life Technologies) for 2 hours at 37oC. Cells were then washed with PBS and fixed for 20 minutes at room temperature using 4% paraformaldehyde and washed with PBS. Cells were treated for 20 mins with shaking with a cell permeabilization buffer (0.5% Triton-X100, 0.5 M EDTA) and washed with PBS. The Click-iT reaction cocktail according to kit instructions was prepared fresh and added to cells for 30 minutes at room temperature, shielded from light. Cells were then washed with PBS before adding a DAPI stain (Thermo Fisher Scientific, D1306) for 30 minutes at room temperature, shielded from light. Cells were washed and kept in PBS until ready for imaging. Imaging was performed using the Ti2-E inverted microscope (Nikon) using DAPI and FITC lasers at a 10x objective. All samples were in triplicates.

###### Analysis

Images were analyzed using ImageJ. DAPI-positive cells were quantified within a field of view, followed by quantification of EdU-positive cells. Percent ratios were obtained by dividing the number of EdU-positive cells by the number of DAPI-positive cells.

###### Protein extraction and sample preparation from mouse brain tissue

Tissue lysates were prepared by homogenizing fresh-frozen frontal cortex samples in 200 μL of RIPA buffer supplemented with 1 mM EDTA, 2.5 mM MgCl2, and a protease inhibitor cocktail (Nacalai Tesque; 25955-11) using zirconia beads (TOMY; ZB-20) in a Micro Smash homogenizer (TOMY; MS-100) at 4,500 rpm and 4 °C for 1 min. The homogenates were incubated with shaking at 4 °C for 1 h, followed by two sequential centrifugation steps at 14,000 rpm and 4 °C for 10 and 30 min, respectively, with the supernatant collected after each step. Protein concentrations in the final supernatants were determined using a BCA protein assay kit (Takara Bio; T9300A). Samples were adjusted to a final protein concentration of 2 mg/mL using Laemmli buffer and RIPA buffer and then heated at 65 °C for 5 min.

###### Immunoblotting

Protein extracts (200 μg per lane) were separated by SDS-PAGE and transferred onto PVDF membranes. After blocking with 5% skim milk in TBS-T (50 mM Tris-HCl pH 8.0, 150 mM NaCl, and 0.05% Tween-20), the membranes were probed with antibodies. The proteins were detected with the ECL system using ChemiDoc Imaging System (Bio-Rad). Band intensity was measured by Image Lab Software (Bio-Rad).

###### Western Blot Quantification

Western blot images were quantified using ImageJ. Band intensities were measured from TIF images of blots and analyzed in GraphPad Prism. Student t-tests were utilized to measure significance in n=3 biological replicates. Statistical analysis of the Western blotting experiments using mouse brains was performed with on n=4 individual animals.

### Online supplemental material

This article includes five supplemental figures and no videos. Fig. S1 shows that the Sec61-2 aggregate interactome is largely unchanged by loss of Dfm1. Fig. S2 shows the substrate ubiquitination state and the distribution of polyubiquitin between cytosol and membrane. Fig. S3 shows that heterologous expression of human Derlins rescues growth stress, aggregation, and ubiquitin depletion caused by CFTR in yeast. Supplementary Figure 4 shows size-exclusion/purification data for Dfm1, Dfm1-WA, Dfm1-5Aβhp, and Sec61-2 [NOTE TO AUTHORS: this figure’s caption in the source document is a verbatim copy of the main-text Fig. 4 legend (describing the aggregation/reconstitution assay), but the IMAGE itself is a distinct purification/SEC-trace figure, not a repeat of Fig. 4 — the caption needs to be rewritten to describe what this image actually shows; the figure itself should NOT be deleted]. Fig. S5 shows that polyubiquitin accumulates in the ER membrane fraction of Derlin TKO cells. Table S1 lists the yeast strains used in this study, and Table P1 lists the plasmids used in this study.

## Data availability

The proteomics dataset generated during this study are available in the Mendeley Data repository at DOI: 10.17632/hr77x67758.1.

## Acknowledgments

We thank the UCSD Goeddel Family Technology Sandbox for providing the Thermo Scientific Vanquish Neo UHPLC system and Exploris 480 mass spectrometer used in this research to generate the proteomics data. We thank the cryo-electron microscopy facility at the Janelia Research Campus for advice and technical support with the *in vitro* reconstitution experiments. A part of this study was supported by the Frontier Science Research Center, University of Miyazaki.

These studies were supported by Howard Hughes Medical Institute Freeman Hrabowski Program, NIH grant R35GM133565, NSF CAREER grant 2047391, CZI Science Diversity Leadership grant, and a Pew Biomedical Scholars award (to S.E.N.); the Curci Foundation (to D.A.); the Japan Agency for Medical Research and Development (AMED) under Grant Number JP26ek0109776 (to N.M.); and MEXT/JSPS KAKENHI Grant Numbers 25K10202 (to H.K.) and 26K02329 (to H.N.).

## Author contributions

Designed research, D.A., A.C.-P., N.M., J.J.J., H.K., H.N., and S.E.N.; performed research, D.A., A.C.-P., N.M., J.J.J., H.K., H.N., and S.E.N.; analyzed data, D.A., A.C.-P., N.M., J.J.J., H.K., H.N., and S.E.N.; wrote the paper, S.E.N. and D.A. All authors reviewed the results and approved the final version of the manuscript.

